# Olfr2/OR6A2-Dependent Ca^2+^ Signaling Promotes oxLDL Internalization and Inflammatory Foam-Cell Reprogramming

**DOI:** 10.64898/2026.12.08.772256

**Authors:** Adil Ijaz, Recep Uyar, Martina Zoccheddu, Qingkang Lyu, Smriti Parashar, Ravi Komaravolu, Natalya Resto-Trujillo, Sabrina Robichaud, Christian Secchi, Zeneng Wang, Lucia Gemma Delogu, Açelya Yilmazer, Yiliang Chen, Adil Rasheed, Marco Orecchioni

**Author notes:** Equal contribution (Adil Ijaz, Recep Uyar).

## Abstract

**Aims:** Lipid peroxidation generates bioactive aldehydes, but their contribution to macrophage uptake of oxidized low-density lipoprotein (oxLDL) remains unclear. We investigated whether octanal sensing by Olfr2/OR6A2 regulates foam-cell formation and inflammatory reprogramming.

**Methods and Results:** Using Olfr2-deficient *Apoe^−/−^* mice, primary mouse and human macrophages, lipid uptake assays, bulk RNA sequencing, and human plaque spatial profiling, we investigated receptor-dependent responses to oxLDL. Octanal was detected in oxLDL and elevated in atherosclerotic aortas relative to chow-fed controls. Exogenous octanal enhanced oxLDL-induced lipid accumulation and IL-1β release in an Olfr2-dependent manner. Olfr2 deficiency reduced atherosclerosis and macrophage lipid accumulation, impairing oxLDL internalization without altering surface binding or CD36/LOX-1 expression. OxLDL induced Olfr2-dependent Ca^2+^ influx, while cyclic nucleotide-gated channel inhibition reduced lipid uptake and *Cnga1* silencing attenuated lipid accumulation. Olfr2-deficient Bone Marrow Derived Macrophages (BMDMs) exhibited reduced oxidative stress and preserved mitochondrial function. Bulk RNA sequencing revealed a shift from inflammatory and stress-associated pathways toward immunoregulatory programs, including reduced predicted NF-κB, TNF, and IL-1β signaling and increased IL-10 associated signaling. Increased IL-10 secretion further supported this phenotype. Human OR6A2 silencing similarly reduced lipid accumulation and inflammatory responses, while OR6A2-enriched plaque regions exhibited macrophages accumulation with high inflammatory signatures.

**Conclusions:** The octanal Olfr2/OR6A2 axis directly promotes oxLDL internalization and foam-cell formation and is associated with metabolic dysfunction and inflammatory macrophage signaling, identifying OR6A2 as a potential therapeutic target in atherosclerosis.

## 1. Introduction

Atherosclerosis is a chronic inflammatory disease characterized by the accumulation of lipids and immune cells within the arterial wall^1,2^. Retention and oxidative modification of low-density lipoprotein (LDL) in the arterial intima generate oxidized LDL (oxLDL), a major driver of lesion development and progression^3–6^. Recruited monocytes differentiate into macrophages that internalize modified lipoproteins; however, sustained lipid uptake leads to intracellular cholesterol accumulation and foam-cell formation, a defining feature of atherosclerotic plaques^7,8^. As lesions progress, persistent lipid accumulation and inflammation contribute to plaque remodeling and instability, increasing the risk of myocardial infarction and ischemic stroke^3^.

Macrophage lipid accumulation and inflammatory activation are closely interconnected. Uptake and intracellular processing of modified lipoproteins reshape macrophage metabolism and organelle function, including mitochondrial homeostasis^9,10^. Macrophages initially engage adaptive programs that support lipid storage, cholesterol efflux, and cell survival^11,12^. With sustained or excessive lipid loading, however, loss of lipid homeostasis can promote oxidative stress, inflammasome activation, and inflammatory cytokine production^10,13^. Foam-cell formation is therefore a dynamic process that can profoundly alter macrophage function rather than merely reflect passive lipid storage.

Single-cell and spatial transcriptomic studies have revealed substantial heterogeneity among plaque macrophages and challenged a simple distinction between lipid-laden and inflammatory populations^14–17^. TREM2^high^ lipid-associated macrophages exhibit programs associated with lipid metabolism and tissue adaptation, and TREM2 itself promotes oxLDL uptake and foam-cell like macrophage differentiation^18^. Importantly, Dib and colleagues identified a transition from TREM2^high^ macrophages toward a PLIN2^high^/TREM1^high^ lipid-associated state characterized by inflammatory mediators, including *IL1B* and *CCL2*, in human carotid plaques^19^. These findings indicate that lipid-loaded macrophages can acquire inflammatory programs within the plaque microenvironment and support the concept that specific cell-surface receptors actively regulate both macrophage lipid handling and phenotype.

Macrophages recognize and internalize oxLDL through several scavenger receptors, including CD36, LOX-1, SR-A1, and SR-B1^20,21^. These pathways contribute to lipid uptake and foam-cell formation, but lipid accumulation alone does not explain the diversity of inflammatory states observed within atherosclerotic plaques. An important unresolved question is how extracellular lipid-derived signals are sensed by macrophages and translated into coordinated changes in lipoprotein internalization, cellular metabolism, and inflammatory activation.

Olfactory receptors (ORs) are seven-transmembrane G protein-coupled receptors best known for detecting chemical ligands in the olfactory epithelium^22,23^. They constitute one of the largest receptor families, with more than 1,000 genes in mice and approximately 400 in humans^24,25^. ORs are also expressed in nonolfactory tissues, where they have pleiotropic function that regulate diverse cellular processes^26^. In immune cells OR signaling has emerged as a regulator of macrophage migration, cytokine production, and functional state^27–29^. For example, Olfr78 promotes an M2-like phenotype in tumor-associated macrophages and supports protumorigenic functions^29^.

We previously identified olfactory receptor 2 (Olfr2), the murine ortholog of human OR6A2, as a macrophage receptor for octanal, a lipid peroxidation-derived aldehyde^27^. Genetic deletion of *Olfr2* or inhibition of this pathway reduces atherosclerosis, establishing Olfr2 as an inflammatory signaling receptor in macrophages^27^. Consistent with this role, the transcriptional signature of Olfr2^+^ macrophages was found to overlap with foam-cell macrophage clusters identified in single-cell RNA-sequencing datasets from both mouse and human atherosclerotic aortas^30^.

These findings raised the possibility that Olfr2 has a broader function at the interface between lipid sensing and macrophage activation. This possibility is particularly relevant because octanal is generated during lipid oxidation and is present at micromolar concentrations in oxLDL^31^. Yet whether an oxLDL-associated, lipid-derived ligand engages Olfr2 to regulate lipoprotein uptake itself has not been established. More broadly, it remains unknown whether Olfr2/OR6A2 provides a receptor-level mechanism that couples oxidized-lipoprotein internalization and foam-cell formation to macrophage metabolic dysfunction and inflammatory activation.

Here, we directly investigated how Olfr2/OR6A2 contributes to macrophage oxLDL internalization and inflammatory foam-cell formation in atherosclerosis. Using genetic deletion, pharmacological inhibition, and receptor silencing in human monocytes derived macrophages (hMDMs), we demonstrate that Olfr2/OR6A2 detects octanal and promotes enhanced oxLDL internalization independently of changes in surface binding or scavenger receptor (CD36, LOX1) expression. We further identify cyclic nucleotide-gated 1 (*Cnga1)* channel-associated Ca^2+^ signaling as a contributor to this process and show that Olfr2 deficiency preserves mitochondrial function and redirects macrophage transcriptional responses toward an immunoregulatory phenotype. Consistent effects are observed following inhibition or silencing of human *OR6A2* in hMDMs, while spatial analysis of a human atherosclerotic plaque associates OR6A2-positive macrophage regions with proinflammatory signaling programs. Together, these findings establish Olfr2/OR6A2 as a functional regulator of oxLDL uptake which drive macrophage metabolic dysfunction and inflammatory reprogramming.

## 2. Materials and Methods

### 2.1 Animals

All procedures involving live animals were approved by the Institutional Animal Care and Use Committee (IACUC) at Augusta University and conducted in accordance with the National Institutes of Health (NIH) Guide for the Care and Use of Laboratory Animals. C57BL/6J and *Apoe^-/-^* (M & F) mice were purchased from Jackson Laboratories. The *Olfr2^-/-^* mice were generated as previously described by Orecchioni et al. 2022 ^27^. WT (*Olfr2^+/+^*) mice were generated by breeding heterozygous (*Olfr2^+/-^*) littermates from the first generation (F1). This breeding strategy allowed for the generation of *Olfr2* WT and Olfr2-deficient mice for subsequent experiments. Similarly, *Apoe^-/-^Olfr2^-/-^* mice were generated by crossing *Olfr2^-/-^* with *Apoe^-/-^* and then crossing the F1 heterozygous littermates of *Apoe* and *Olfr2* with each other to get double knockout mice. To get the femur and tibia/fibula for bone marrow-derived macrophages (BMDMs), age- and sex matched mice were kept on a chow diet for 8 weeks. For *in vivo* experiments, sex-matched *Apoe^-/-^* and *Apoe^-/-^Olfr2^-/-^* mice were put on a high-fat diet (HFD) containing 0.2% cholesterol and 42 kcal% from fat (cat# 88137, Inotiv) at 6-8 weeks of age and maintained on HFD for at least 8-10 weeks. Mice were euthanized by inhalation of carbon dioxide (100% compressed CO₂) using a gradual-fill method at a displacement rate of 50% of the chamber volume per minute for at least 5 min, followed by exsanguination via cardiac puncture to ensure death, in accordance with institutional IACUC-approved protocols and AVMA guidelines. No survival surgical procedures were performed, and no additional anesthetic or analgesic agents were administered.

### 2.2 Mouse aorta harvest and digestion to get single cell suspension

Aortas were surgically removed and cleared of perivascular adipose tissue. To obtain the single cell suspension, the aortas were individually cut into small pieces and incubated in digestion buffer containing 450 U/mL collagenase I (cat# C0130, Sigma-Aldrich), 60 U/mL DNase I (cat# LS006344, Worthington Biochemical), 60 U/mL hyaluronidase (cat# H3506-1G, Sigma-Aldrich), and 250 U/mL collagenase XI (cat# C7667, Sigma-Aldrich) in Hank’s balanced salt solution (HBSS) for 40 min at 37°C. The digested aortas were filtered using 50μm cell strainer (cat# 04-004-2327, Sysmex Partec) to get single cell suspension. Next, the aortic cells were washed with complete media containing 10% fetal bovine serum (FBS, cat# 100-106, Gemini) and 1% penicillin/streptomycin (cat# 15140122, Gibco-ThermoFisher) in RPMI-1640 (cat# 72400120, Gibco-ThermoFisher) culture medium and used for experiments.

### 2.3 Chemicals

Highly oxidized LDL (oxLDL, cat# 770252-6), and acetylated LDL (acLDL, cat# 770201-7) used for *in vitro* macrophage foam cell formation were purchased from Kalen Biomedical, LLC. Water-soluble cholesterol (WSC, cat# C4951-30MG) was purchased from Millipore Sigma. BMDMs were incubated with 50 μg/mL ox-LDL or acLDL for 24 h at 37 °C to make foam cell-like macrophages. Octanal (cat# O5608), agonist of Olfr2, citral (cat# C83007), antagonist of Olfr2, and dimethyl sulfoxide (DMSO, cat# D2650) were purchased from Sigma-Aldrich, and lipopolysaccharide (LPS, cat# tlrl-3pelps) was purchased from Invivogen. A stock solution of 10 mM of both octanal and citral was prepared in DMSO and working concentrations of octanal (10 μM) and citral (50 μM) were used for *in vitro* experiments. Calcium channel blocker L-cis-diltiazem (LCD) was purchased from Abcam (cat# ab120532). CD36 inhibitor Sulfosuccinimidyl oleate sodium (SSO) was purchased from MedChem express (HY-112847A).

### 2.4 Bone marrow cell isolation and generation of BMDMs

Bone marrow was isolated from age- and sex-matched female and male Olfr2 WT and *Olfr2^⁻/⁻^* mice by flushing the femurs and tibias. No sex-based differences were observed. Bone marrow cells were passed through a 70 μM cell strainer (cat# 431751, Corning) to get a single cell suspension and resuspended in complete RPMI-1640 culture media supplemented with mouse recombinant macrophage-colony stimulating factor (MCSF; cat# 315-02, Peprotech) at 20 ng/mL, and seeded at a concentration of 1.5×10^6^ cells/mL in a 6-well culture plate (cat# 657-185; Cellstar) at 37 °C with 5% CO2 for 7 days to differentiate to BMDMs. On day 7, the media containing floating cells was aspirated, the cells were washed once with PBS, and plate-adherent BMDMs were used for further experiments.

### 2.5 Human monocyte-derived macrophages (hMDMs)

Peripheral blood mononuclear cells (PBMCs) from healthy donors were purchased from the Georgia Cancer Center Biorepository in Augusta, Georgia, USA. The use of these samples for research was determined to be exempt from Institutional Review Board (IRB) review. Written informed consent was obtained from all donors prior to sample collection. All procedures involving human samples were conducted in accordance with the principles of the Declaration of Helsinki. EasySep™ Human Monocyte Enrichment Kit (cat#19058, StemCell) was used to enrich human monocytes from PBMCs according to the manufacturer’s instructions. Enriched monocytes were resuspended in complete RPMI-1640 culture media supplemented with 50 ng/mL recombinant human MCSF (cat#300-25, Peprotech) and seeded at a concentration of 1.5×10^6^ cells/mL for 7 days at 37°C with 5% CO2 in a 6-well culture plate (cat# 657-185; Cellstar). On day 7, the culture supernatant was removed, and the cells were washed with PBS. The differentiated macrophages were used for further experiments.

### 2.6 BODIPY staining of BMDMs

BMDMs (2.5 x 10^5^) from WT and *Olfr2^-/-^* mice were plated in a 24-well culture plate and allowed to adhere overnight. Next, the BMDMs were stimulated with oxLDL (50 μg/mL), acLDL (50 μg/mL), or WSC (20 μg/mL) for 24h at 37°C. Following stimulation, the culture media was aspirated, and cells were washed once with PBS followed by incubation with BODIPY 493/503 (cat# D3922, Invitrogen, 10μM) dye for 20 min at 37°C to quantify the neutral lipid content.

For Olfr2 blockade, the cells were pretreated with citral (50 μM; cat# C83007-5ML, Sigma-Aldrich) for 30 min before the addition of oxLDL (50 μg/mL), followed by incubation for 24 h. For Olfr2 stimulation, octanal (10 μM; cat# 05608-25ML, Sigma-Aldrich) was added to oxLDL (50 μg/mL), and the cells were treated with the oxLDL–octanal mixture for 24 h. Following stimulation, the cells were stained with BODIPY 493/503 as described above.

### 2.7 Binding and uptake of Dil-oxLDL by BMDMs

WT and *Olfr2^-/-^* BMDMs (2.5 x 10^5^) were seeded in 24-well plates. To assess oxLDL binding, BMDMs were incubated with Dil-labelled high oxidized low-density lipoprotein (Dil-oxLDL, 50 μg/mL, cat# 770262-9, Kalen Biomedical LLC) at 4°C for 30 min. To assess oxLDL uptake, BMDMs were incubated with DiI-oxLDL (50 μg/mL) at 37°C for 30 min or 4 h. Following incubation, the supernatants were removed, and the cells were washed twice with PBS. DiI-oxLDL binding and uptake were subsequently quantified by flow cytometry.

To quench the surface bound Dil-oxLDL after stimulation at 37 °C, BMDMs were washed with glycine buffer (200 mM, 2 pH) and subsequently neutralized with complete RPMI medium as previously described ^32^.

### 2.8 Plasma lipid profile analysis

Plasma was isolated from whole blood collected in ethylenediaminetetraacetic acid (EDTA) coated blood collection tubes from non-fasted *Apoe^-/-^* and *Olfr2^-/-^Apoe^-/-^* mice (M) by centrifugation at 1,000 × g for 15 min at 4 °C. Total cholesterol (TC) and triglyceride (TG) levels were quantified using Total Cholesterol Reagent (Thermo Fisher Scientific; cat# TR13421) and Triglycerides Reagent (Thermo Fisher Scientific; cat# TR22421) according to the manufacturer’s instructions. Briefly, reagents were added to plasma samples at a 1:100 ratio and incubated for 5 min at 37 °C. Absorbance was then measured at 520 nm at 37 °C. Standards for both TG and TC were included to quantify their plasma concentrations.

### 2.9 Seahorse XF analysis

Oxygen consumption rate (OCR) and extracellular acidification rate (ECAR) measurements were performed using the Agilent Technologies Seahorse XF96 Real-Time ATP Rate Assay Kit (cat# 103592-100, Agilent Technologies) according to the manufacturer’s instructions. Briefly, WT and Olfr2^-/-^ macrophages (2 × 10^5^/well) were seeded into Agilent Seahorse XFe96 cell culture plates (cat. # 103794-100) and stimulated with 50 μg/mL oxLDL for 4 h at 37 °C. Following stimulation, oxLDL was removed and cells were incubated for 45 min in assay buffer supplemented with 10 mM XF glucose (cat# 103577-100, Agilent Technologies), 1 mM pyruvate (cat# 103578-100, Agilent Technologies), and 2 mM L-glutamine (cat# 103579-100, Agilent Technologies) at 37 °C in a non-CO2 incubator. OCR and ECAR were then measured at 37 °C using Seahorse XFe96 analyzer. Oligomycin (1.5 μM) was injected first, followed by rotenone/antimycin A (0.5 μM), to assess mitochondrial and nonmitochondrial respiration, respectively. Mitochondrial and glycolytic ATP production rates were calculated according to the manufacturer’s instructions.

### 2.10 Quantitative Real-Time PCR

BMDMs and hMDMs at a concentration of 0.5 × 10^6^ cells/mL were plated in a 12 well culture plate and stimulated with 50 µg/mL oxLDL or left untreated for 24h at 37°C with 5% CO2. After stimulation, culture media was removed, and cells were washed once with PBS followed by resuspension in 500 µL Qiazol (cat# 79306, QIAGEN). RNA was extracted using the Qiagen RNeasy Micro Kit (cat# 74004) following manufacturer’s protocol, and quantification was performed using a Nanodrop spectrophotometer (Thermofisher Scientific). RNA (500 ng) was transcribed to cDNA using High-Capacity Reverse Transcription Kit (cat# 205111, Applied Biosystems). Quantitative Real-time PCR was performed according to the PowerTrack SYBR green master mix user manual (cat# A46109, Applied Biosystems) using QuantStudio 5 Real-Time PCR system (Applied biosystems). Data were analyzed using the 2^-ΔΔCT^ method, with Gapdh as the reference gene.

### 2.11 Flow cytometric analysis

For flow cytometric analysis, aortas from *Apoe^-/-^*, and *Apoe^-/-^Olfr2^-/-^* mice were cut into small pieces and digested as described above to get single cell suspension. Aortic single cell suspension was first stained with BODIPY 493/503 (cat# D3922, Invitrogen, 10μM) dye for 20 min at 37°C to quantify the neutral lipid content. Next, the cells were incubated with mouse Fc block solution (cat# 422301, Biolegend) for 30 min at RT. The cells were stained with anti-Olfr2/OR6A2 (1:400, cat# OSR00013W, ThermoFisher) antibody for 30 min on ice followed by staining with a cocktail of antibodies (Table 1) in staining buffer consisting of PBS with 2% FBS, for 20 min at RT. Next, the cells were washed 2X with staining buffer and then stained with Live/Dead Blue fixable viability dye (1:1000, Invitrogen) for another 20 min at RT in dark. Following staining, cells were analyzed using a flow cytometer (Cytek Aurora) with Spectral Flo software (BD Biosciences) for data acquisition and FlowJo software (Treestar Inc) for data analysis.

**Table 1:** Antibodies used for flow cytometry.

| **Antibody/Stain** | **Clone** | **Dilution** | **Catalogue number** | **Manufacturer** |
|---|---|---|---|---|
| Anti-mouse/human CD11b-PE/Cyanine 7 | M1/70 | 1:200 | 101215 | BioLegend |
| Anti-mouse CD45-Alexa Flour 700 | 30-F11 | 1:400 | 103128 | BioLegend |
| Anti-mouse F4/80-Brilliant Violet 421 | BM8 | 1:100 | 123132 | BioLegend |
| Anti-mouse CD64-Brilliant Violet 711 | X54-5/7.1 | 1:100 | 139311 | BioLegend |
| Anti-mouse CD36 APC/Fire 750 | HM36 | 1:400 | 102617 | BioLegend |
| Anti-mouse CD11c-Brilliant Violet 570 | N418 | 1:100 | 117331 | BioLegend |
| Anti-mouse TCRβ- Alexa Flour 647 | H57-597 | 1:200 | 109217 | BioLegend |
| Anti-mouse CD19-APC/Fire810 | 6D5 | 1:200 | 115577 | BioLegend |
| Lox1-monoclonal antibody | 214012 | 1:100 | MA5-23895 | Invitrogen |
| Olfr2 Polyclonal Antibody | N/A | 1:400 | OSR00013W-100UL | Invitrogen |
| Goat-anti-Rabbit IgG Highly Cross Absorbed Secondary Antibody- Alexa Flour 594 | N/A | 1:200 | A-11037 | Invitrogen |
| BODIPY- 493/503 | N/A | 1:1000 | D3922 | Invitrogen |
| Live/Dead Fixable Blue Dead Cell stain | N/A | 1:1000 | L23105 | Invitrogen |

As described for aortic cells, WT and *Olfr2^-/-^* BMDMs were stained with BODIPY, followed by staining for CD36 and LOX-1 for 20 min at RT in staining buffer consisting of PBS supplemented with 2% FBS. The cells were then washed twice with staining buffer and stained with Live/Dead Blue fixable viability dye (1:1,000; Invitrogen) for 20 min at RT in the dark. Following staining, the cells were analyzed by flow cytometry as described above.

### 2.12 ROS detection assay

Mouse BMDMs (WT and *Olfr2^-/-^*) were seeded in 96-well plate at a density of 1×10^5^ cells/mL and incubated overnight at 37°C with 5% CO2. Next, the cells were stimulated with oxLDL (50 μg/mL) for 24 h at 37°C incubator with 5% CO₂. Following stimulation, culture medium was discarded, and the cells were washed twice with PBS. The cells were subsequently incubated with 100 μL of prewarmed RPMI-1640 without phenol red containing 5 μM MitoSox^TM^ Red reagent (cat # M36008, Thermo Fisher) to assess mitochondrial superoxide levels, and 10 μM dihydrorhodamine (DHR) 123 (cat# D23806, Thermo Fisher), to assess reactive oxygen species (ROS) levels for 30 min at 37°C. After incubation, cells were washed with PBS, and fluorescence was measured using a Spectramax 2213 spectrophotometer (Molecular Devices).

### 2.13 Mitochondrial health analysis

BMDMs from WT and *Olfr2^−/−^* mice were stimulated with oxLDL (50 μg/mL) for 24 h or left untreated and maintained at 37°C incubator with 5% CO₂. Following oxLDL stimulation, culture supernatants were aspirated, and cells were washed twice with PBS. Cells were then incubated with 100 nM tetramethylrhodamine methyl ester (TMRM; cat # 134361, Thermo Fisher) to assess mitochondrial membrane potential and MitoTracker Green FM (MTG; cat # M46750, Thermo Fisher) to assess mitochondrial mass, for 30 min at 37°C in the dark, followed by washing with PBS. Fluorescence was measured by flow cytometry using appropriate excitation and emission settings.

### 2.14 RNAseq analysis

BMDMs from WT and *Olfr2^-/-^* mice were stimulated with oxLDL or left untreated for 24 h at 37°C with 5% CO2 incubator. After incubation, cells were washed with PBS and lysed in 500 μL of Qiazol (cat# 79306, QIAGEN). Total RNA was extracted by chloroform-induced phase separation, followed by collection of the RNA-containing aqueous phase and further purification using the RNeasy Micro Kit (cat# 74004, QIAGEN), according to the manufacturer’s instructions. RNA quality was assessed using Bioanalyzer 2100 (Agilent Technologies). Library preparation was done with the SMARTer® Stranded Total RNA Sample Prep Kit 443 (Takara Bio USA, Inc., cat# 634878) which incorporated RiboGone™ and SMART® (Switching Mechanism at the 5’ end of RNA Template) technologies along with PCR amplification generating Illumina-compatible libraries without adapter ligation. Library quality was assessed utilizing the TapeStation 2000 (Agilent Technologies), and concentrations were measured before sequencing using Qubit (Thermo Fisher Scientific). Dual-indexed i5/i7 paired-end libraries were sequenced on the NovaSeq 6000 system (Illumina). Following sequencing, reads were aligned to the mouse reference genome GRCm39 using STAR, with Ensembl release 103 annotations. Gene-level counts were generated using featureCounts and used as input for differential gene expression analysis with DESeq2. Transcriptomes were mapped to the Ensemble mouse genome release 39 with annotation release 103. Post-mapping quality control was performed to exclude poor-quality samples. Differential gene analysis and volcano plot generation were conducted using R packages DESeq2 and ggplot2. Enrichment pathway analysis was performed using the Gene ontology database, and Ingenuity pathway analysis (IPA).

### 2.15 Oil Red O (ORO) staining of BMDMs

BMDMs (2.5 x 10^5^) from WT and *Olfr2^-/-^* mice were plated on glass slides in 24 well culture plate and stimulated with 50 μg/mL of oxLDL, upon reaching confluence, for 24h at 37 °C. Next, the culture media was aspirated, and cells were washed once with PBS followed by fixation with 2%PFA for 10 min at RT. The cells were washed again with PBS and rinsed with 60% isopropanol for 30 s. Next, the cells were stained with Oil Red O (ORO) working solution for 1 min at 37 °C in dark. The cells were destained with 60% isopropanol for 15 s and washed with PBS three times for 5 min each. The slides were mounted using glycerol (cat# G5516-100ML, Sigma-Aldrich) and analyzed with a light microscope (Zeiss) and imaged with Image-Pro Plus software.

### 2.16 Cytokine analysis

Since oxLDL alone is not a strong inducer of IL-1β release, mouse BMDMs (WT and *Olfr2^-/-^*) were seeded at 1 × 10⁵ cells in 96-well culture plate. After overnight incubation at 37°C incubator with 5% CO₂, the medium was replaced, and cells were pretreated with 50 ng/mL LPS for 4 h. LPS-pretreated and untreated cells were then incubated with octanal (Oct, 10 μM), oxLDL (50 μg/mL) for 20 h. Supernatants from BMDMs, hMDMs, as well as plasma samples from *Apoe^-/-^* and *Olfr2^-/-^Apoe^-/-^* mice (M) were collected and stored at −80°C until further analysis using LEGENDplex human and mouse inflammation panel (Biolegend) using the manufacturer’s protocol. Samples were analyzed with FACS Canto II (BD Biosciences).

### 2.17 Western blot

WT or *Olfr2^-/-^* BMDMs (1 × 10^6^) were stimulated with oxLDL (50 μg/mL). Next, the cells were lysed on the culture plate using 1X Laemmli buffer, and the lysates were heated at 65 °C for 10 min in a thermomixer and separated on a 12% SDS–polyacrylamide gel.

Proteins were then transferred onto a nitrocellulose membrane (Amersham, #GE10600001). Next, the membrane was blocked with 5% skim milk for 1h at room temperature (RT) and subsequently incubated overnight (16 h) at 4 °C with anti-BiP (Cell Signaling, #3177, 1:1000), anti-IRE1 (Cell Signaling, #3294, 1:1000), and anti-GAPDH (Cell Signaling, #5174, 1:4000) primary antibodies. Following primary antibody incubation, the membrane was incubated with HRP-conjugated anti-rabbit IgG secondary antibody (Cell Signaling, #7074, 1:10,000) for 1h at RT and eventually developed using SuperSignal™ West Femto Maximum Sensitivity Substrate (Thermofisher, #34096).

### 2.18 Confocal microscopy

Olfr2, and CD36 expression was assessed in WT and *Olfr2^-/-^* BMDMs by confocal microscopy. Briefly, 2 x 10^5^ WT and *Olfr2^-/-^* BMDMs were seeded in 8-well Ibidi chamber slides and incubated for 4 h at 37 °C to attach to the wells. The cells were left untreated or stimulated with oxLDL (50 μg/mL) for 4h at 37 °C. Following stimulation, the cells were fixed with 2% paraformaldehyde (Alfa Aesar, Haverhill, MA, USA) for 10 min at RT. Next, the fixative was removed and the cells were washed with PBS and blocked with 2% BSA in PBS for 1h at 4 °C, followed by overnight incubation at 4 °C with rabbit anti-Olfr2 (1:400, OSR00013W-100UL, Invitrogen) and rat anti-mouse CD36 primary antibodies (1:200, MCA2748GA, BIO-RAD) in 2% bovine serum albumin (BSA) solution in PBS in a humidified chamber. After washing, cells were incubated with goat anti-rabbit Alexa Fluor 488 (1:250, cat#A-11008, Invitrogen) and donkey anti-rat Alexa Fluor 647 secondary antibodies (1:500, cat# A78947, Invitrogen) for 2h at RT in 2% BSA solution. Nuclei were stained with Hoechst (1:1000) for 10 min at RT. Cells were washed twice with PBS for 5 min after each staining step, maintained in PBS, and imaged using a Leica Stellaris 5 confocal microscope equipped with 63X oil-immersion objective. Image processing was performed using QuPath (v0.5.1-x64).

### 2.19 Octanal detection in aortas and oxLDL by mass spectrometry

Octanal levels in aortic tissues from *Apoe^-/-^* mice (M) on HFD and WT mice on chow diet for 8 weeks, and oxLDL were quantified by liquid chromatography–tandem mass spectrometry (LC–MS/MS) using the previously described method ^27^. Briefly, samples were spiked with a known amount of stable-isotope-labeled octanal internal standard before derivatization with 3-nitrophenylhydrazine (3-NPH) in the presence of 1-ethyl-3-(3-dimethylaminopropyl) carbodiimide (EDC). The resulting 3-NPH–octanal derivative was separated on a Titan™ C18 UHPLC column (1.9 µm, 100 × 2.1 mm; Supelco) using water containing 0.01% formic acid and acetonitrile containing 0.01% formic acid as mobile phases under gradient conditions. Detection was performed by positive-mode electrospray ionization multiple-reaction monitoring (ESI-MRM) using the transition m/z 264.2 → 119.1 for 3-NPH–octanal. The d16-octanal internal standard was monitored using the transition m/z 280.2 → 120.2, which was experimentally verified. Calibration standards and quality-control samples underwent the same derivatization procedure as the biological samples. Octanal was quantified using the analyte-to-internal-standard peak-area ratio and an external calibration curve. Appropriate blanks and quality-control samples were included to assess analytical performance. Concentrations were corrected for sample dilution and normalized to oxLDL protein content.

### 2.20 Citral injection in Apoe^-/-^ mice

*Apoe^-/-^* mice (F), 6-8 weeks old, were fed HFD for 8 weeks to develop atherosclerosis, and injected with citral (10mg/kg, cat# C83007-5ML, Sigma Aldrich) or vehicle (DMSO) intraperitoneally (i.p) every third day for one month starting from 4 weeks of HFD. At the end of citral injections, aortas were harvested and processed for flow cytometry as mentioned above and stained with BODIPY 493/503 (cat# D3922, Invitrogen, 10μM) dye for 20 min at 37°C to quantify the neutral lipid content in aortic macrophages.

### 2.21 Knockdown (KD) of OR6A2 and Cnga1 using siRNA

Human macrophages (hMDMs) and BMDMs were cultured in complete RPMI-1640 media as described above. For gene knockdown, 2 x 10^6^ cells were transfected with 10nM of specific small interfering RNA (siRNA) for OR6A2 (cat# AM16708, Ambion) and Cnga1 (cat# 4390771, Ambion) in hMDMs and BMDMs respectively, or with scrambled RNA (si scramble) that acts as a control, as it does not target any gene, using human macrophage nucleofection (cat# VPA-1008, Lonza) kit and mouse macrophage nucleofection kit (cat# VPA-1009) following the manufacturer’s protocol using Amaxa Nucleofector II. Next, 5 x10^5^ cells per well were plated in 12 well culture plate with warm complete RPMI media at 37 °C for 48 hours. After that the cells were used for subsequent assays, and the efficiency of gene KD was confirmed using RT-qPCR.

### 2.22 En face lesions quantification in whole aortas

The aortas were explanted from *Apoe^-/-^* and *Apoe^-/-^Olfr2^-/-^* mice (M) and incubated with 4% PFA for 24h at 4 °C followed by washing with 70% ethanol for 5 min in the petri dish. Next, the aortas were stained with Sudan IV solution for 6 min and then again washed with 80% ethanol to remove extra stain. The aortas were opened and pinned on petri dish and analyzed using Olympus SZX10 microscope. En face lesions quantification was performed using QuPath (v0.5.1-x64). The analyzed region extended from the aortic arch, including the proximal aortic branches, through the distal end of the aorta at the iliac bifurcation. Sudan IV–positive areas were identified as atherosclerotic lesions, and lesion burden was expressed as the percentage of the total analyzed aortic surface area occupied by Sudan IV–positive lesions.

### 2.23 OR6A2 immunohistochemical staining of human atherosclerotic aorta

The human aortic specimen was obtained from a 64-year-old female patient undergoing surgical repair of an ascending aortic aneurysm extending from the sinotubular junction to the left subclavian artery. The patient had a history of smoking and hypercholesterolemia and was not receiving statin therapy prior to surgery. Written informed consent was obtained from the patient before tissue collection. The study was reviewed and approved by the Ethics Committee of the University of Cologne (Germany) and conducted in accordance with the principles of the Declaration of Helsinki. Harvested aortic tissue was cut into longitudinal strips and fixed with Zinc formalin solution (Cat# Z2902-3.75L, Signa-Aldrich). The specimen was then divided in blocks. Serial sections of 4 μm wall thickness of harvested aortas on a glass slide were done by core facility at Augusta University. The sections were deparaffinized and rehydrated before immunofluorescence staining. Next, the slides were blocked with blocking buffer containing 2% BSA in PBS for 2h at 4°C and stained with rabbit-anti-OR6A2 (1:400, cat# SAB4503428-100UG, Sigma-Aldrich) polyclonal antibody overnight in dark at 4°C. The next day the slides were washed with PBS and stained with goat-anti-rabbit AF594 (1:250, cat#A-11008, Invitrogen) secondary antibody for 2h at RT in dark followed by nuclear staining with Hoechst for 10 min in dark at RT. The slides were washed twice in between the staining steps with ice cold PBS and mounted using ProLong^TM^ glass antifade (cat# P36984, Invitrogen) mounting medium. The slides were analyzed using Axioscan 7 slide scanner.

### 2.24 Spatial transcriptomics, CosMx™ spatial molecular imager (SMI)

Formalin-fixed, paraffin-embedded (FFPE) human aortic tissue collected as reported above was sectioned at 4 µm onto Leica BOND Plus slides, baked overnight at 37°C, and stored at 4°C. Before processing, slides were baked overnight at 60°C and prepared according to Bruker Spatial’s CosMx SMI protocol. Briefly, sections were deparaffinized, subjected to antigen retrieval, rinsed in DEPC-treated water and 100% ethanol, and mildly digested with proteinase K. Slides were subsequently incubated with 0.001% fiducial solution, fixed with 10% neutral buffered formalin, quenched, and blocked with 100 mM NHS-acetate. The Human Universal Cell Characterization Panel (1000-plex) probes were denatured at 95°C for 2 minutes, snap-cooled, and diluted to 1 nM in hybridization buffer containing CosMx Buffer R and RNase inhibitor. Slides were hybridized overnight at 37°C for 16 hours, washed, stained with DAPI, and incubated for 1 hour with morphology antibodies against CD298/B2M, PanCK, CD45, and CD68. Following washing, slides were assembled with CosMx flow cells and loaded onto the SMI instrument. Fields of view (FOVs; 0.5 × 0.5 mm) were selected, and eight Z-stack images (0.8 µm steps) were acquired per FOV. Morphology imaging was performed using fluorescence channels corresponding to CD298/B2M (488 nm), PanCK (530 nm), CD45 (594 nm), CD68 (656 nm), and DAPI (385 nm). RNA detection was performed through iterative reporter hybridization, imaging, and UV-mediated fluorophore cleavage, with data transferred in real time to the Spatial Informatics Platform (SIP). Transcript decoding, quality control, normalization, and initial cell segmentation were performed using the AtoMx Spatial Informatics Platform. Data quality was assessed using per-cell RNA counts, number of detected genes, negative-probe and false code counts, and recorded cell-level QC flags. Cell-level QC criteria comprised ≥ 20 RNA counts, a negative-probe fraction ≤ 0.10, an RNA-count-to-detected-gene ratio >1, and a passing cell-area QC flag. Cell-level expression matrices and spatial coordinates were exported for downstream analysis in R (v4.3.x; Seurat, SingleR, CellChat, edgeR, limma, and clusterProfiler) and Python (v3.10; Scanpy, Squidpy, and scikit-image). Because the targeted panel did not include transcripts corresponding to the *OR6A2* gene, expression of the OR6A2 protein was evaluated on serial tissue sections by immunofluorescence (IF). Spatial integration between CosMx transcriptomic maps and IF images was performed by co-registration of serial sections using morphological landmarks and FOV-level spatial alignment approaches similar to previously described spatial multimodal integration strategies ^33^. Based on the IF signal intensity, FOVs were stratified into OR6A2-high (OR6A2⁺) and OR6A2-low (OR6A2⁻) regions, and all downstream spatial analyses were performed using this classification. Cell type annotation was performed using the SingleR algorithm with a published single-cell reference data of human aortic immune cells ^34,35^. Given the restricted gene coverage of the targeted panel, macrophage subtype annotation was refined through a consensus strategy combining SingleR predictions with marker-based classification, enabling more reliable identification of macrophage states. Cell–cell communication networks were inferred using CellChat to identify signaling pathways enriched in OR6A2-associated microenvironments ^36^. In addition, macrophages located within OR6A2⁺ and OR6A2⁻ FOVs were aggregated using a pseudobulk transcriptomic framework, and differential gene expression analysis was performed to identify transcriptional programs distinguishing these spatial niches. The resulting gene sets were subjected to functional enrichment analysis using Gene Ontology (GO) pathway analysis implemented in clusterProfiler to identify biological processes associated with OR6A2-linked macrophage phenotypes.

### 2.25 Calcium influx analysis

To determine calcium influx in WT and *Olfr2^-/-^* BMDMs, the cells were stained with Flou-4 AM (2 μM, cat# F14201, ThermoFischer) dye in phenol red free RPMI media for 20 min at 37°C. Following incubation, the cells were washed twice with PBS and resuspended in phenol red free RPMI media and incubated in 37°C incubator for another 20 min. Next, the calcium influx was analyzed by flow cytometry. Baseline signal was determined by running the samples for 1 min, and then immediately the stimulants (oxLDL, Oct, LDL) were added in the cells and calcium influx was recorded for next 2 min.

### 2.26 Statistical analyses

Statistical analyses were performed using GraphPad Prism. One-way or two-way analysis of variance (ANOVA), followed by Tukey’s multiple-comparison test, was used as appropriate. Where applicable, statistical significance was also determined using an unpaired t-test with Welch’s correction. The specific statistical tests used are indicated in the corresponding figure legends. Data are presented as mean ± SEM, and a P value < 0.05 was considered statistically significant.

## 3. Results

### 3.1 Olfr2 deletion reduces while agonism with octanal promotes macrophage lipid accumulation

We previously found that Olfr2 identifies a monocyte-derived, inflammatory, foam cell-like macrophage population in atherosclerotic aortas^30^. Here we asked whether Olfr2 signaling directly modulates oxLDL accumulation *in vitro*. After 24 hours of oxLDL exposure (50µg/mL), *Olfr2*^−/−^ BMDMs accumulated less neutral lipid than WT cells by BODIPY and Oil Red O staining (**Figure 1A-1C**). Interestingly this phenotype was restricted to oxLDL exposure only, since lipid accumulation after acetylated LDL (50µg/mL) or water-soluble cholesterol (20µg/mL) did not differ between genotypes (**Supplemental Figure 1A-1B**). Mass spectrometry confirmed µM levels of octanal, an established Olfr2 ligand^27,31^, in the tested oxLDL (**Supplemental Figure 1C**). Interestingly, octanal levels were more than 50-fold higher in aortas from atherosclerotic *Apoe^-/-^* mice compared with those from WT chow controls (**Supplemental Figure 1D)**. Citral pretreatment reduced oxLDL-induced lipid accumulation in BMDMs and RAW264.7 cells (**Figure 1D; Supplemental Figure 1E).** *Apoe*^−/−^ mice (F), treated with the Olfr2 antagonist citral every 3^rd^ day for 4 weeks showed reduced neutral lipid content in aortic macrophages (**Figure 1E-1G**). To further test whether Olfr2 contributes to macrophage foam cell formation and disease progression *in vivo*, *Apoe*^−/−^*Olfr2*^−/−^ and *Apoe*^−/−^ male mice were fed a high-fat diet for 10 weeks (**Supplementary Figure 2A**). En face Sudan IV staining showed an approximately 50% reduction in aortic lesion area in *Apoe*^−/−^*Olfr2*^−/−^ mice (**Supplementary Figure 2B-2C**). Aortic CD64^+^F4/80^+^ macrophages from double-knockout (DKO) mice also contained less neutral lipid, measured by BODIPY median fluorescence intensity (MFI, **Supplementary Figure 2D**). Body weight and plasma cholesterol and triglycerides did not differ between groups (**Supplemental Figure 2E-2G**). Thus, genetic and pharmacological disruption of Olfr2 reduced macrophage foam cell formation *in vivo* independently of systemic lipid concentrations.

**Figure 1.**
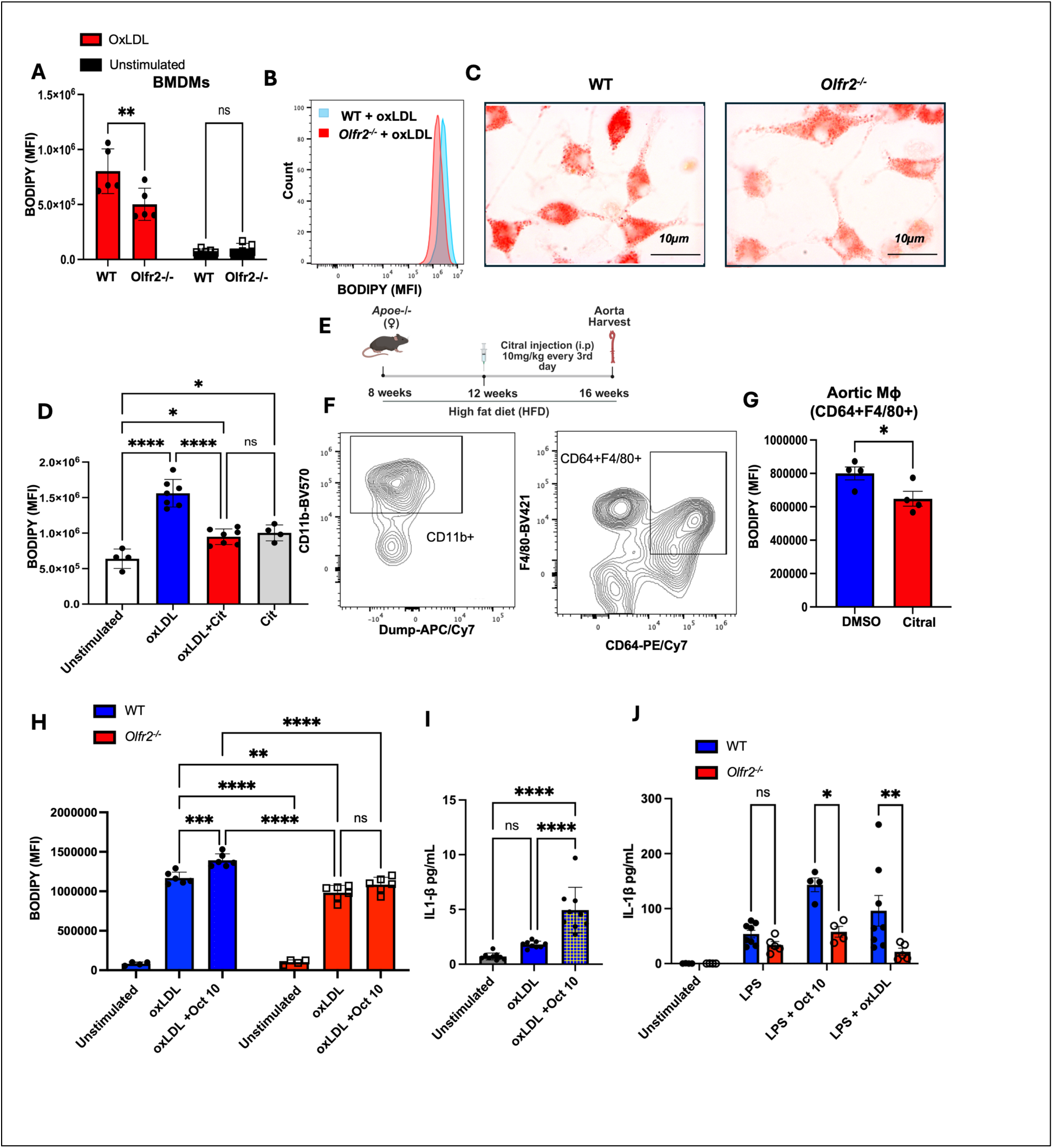
Deficiency or agonism of Olfr2 modulates lipid accumulation in macrophages. **(A)** BODIPY fluorescence (n=5), **(B),** histogram, and **(C)** Oil Red O staining showing lipid accumulation in WT and *Olfr2^-/-^* BMDMs stimulated with oxLDL (50 μg/mL) for 24h at 37 °C. Scale bar 10µm **(D)** BODIPY median fluorescence intensity (MFI) in BMDMs following Olfr2 blockade with citral pretreatment (50 μM, 30 min) followed by stimulation with oxLDL (50 μg/mL) (n=4-6) for 24h at 37 °C. **(E)** Experimental design, (**F**) gating strategy for CD64+F4/80+ aortic macrophages, and **(G)** BODIPY MFI fluorescence in CD64+F4/80+ aortic macrophages in vehicle- or citral-treated *Apoe^-/-^* female mice (n=4 per group) fed a HFD for 8 weeks. **(H)** BODIPY fluorescence in WT and Olfr2^-/-^ BMDMs stimulated with oxLDL (50μg/mL) containing octanal (10 μM, n=6). **(I-J)** IL-1β release in WT BMDMs stimulated with **(I)** oxLDL (50μg/mL) containing octanal (10 μM, n=9), and **(J)** WT and *Olfr2^-/-^* BMDMs pretreated with LPS (50ng/mL) for 4h followed by oxLDL (50μg/mL) or octanal (10μM) stimulation for 20 hours (n=4-8). Data are presented as mean ± SEM. * p < 0.05, ** p < 0.01, *** p < 0.001. p calculated by unpaired t-test with Welch correction for G; One-Way ANOVA followed by Tukey’s multiple comparisons test for D, I, and Two-Way ANOVA test followed by Tukey’s multiple comparisons for A, H, and J.

Interestingly, Olfr2 agonism by the addition of octanal (10 μM) to oxLDL increased lipid accumulation in WT BMDMs and did not in *Olfr2^−/−^* BMDMs (**Figure 1H**). Together, these findings suggest that octanal present in oxLDL contributes to macrophage lipid accumulation through an Olfr2-dependent signaling and that increasing ligand availability further enhances this response.

To determine whether Olfr2 could modulate the oxLDL-induced inflammatory responses ^13,37^, we assessed IL-1β release in WT and *Olfr2^−/−^* BMDMs. In unprimed WT BMDMs, oxLDL alone did not significantly increase IL-1β release, whereas oxLDL supplemented with octanal (10 μM) produced a small but significant increase (**Figure 1I**). To enhance the signal we used lipopolysaccharide (LPS, 50ng/mL) for 4 hours of priming; after priming, oxLDL addition (50µg/mL) induced a strong IL-1β release in WT BMDMs which was significantly decreased in *Olfr2*^−/−^ BMDMs (**Figure 1J**). These data link Olfr2-signaling to oxLDL dependent inflammatory output in macrophages.

### 3.2 Olfr2 promotes a post-binding step in CD36-dependent oxLDL internalization

To determine whether Olfr2 deficiency affects oxLDL uptake, we first assessed DiI-oxLDL (50 µg/mL; 30 min) binding at 4°C. Surface binding was comparable between WT and *Olfr2^−/−^* BMDMs (**Figure 2A**). In contrast, DiI-oxLDL accumulation at 37°C was significantly reduced in *Olfr2^−/−^* BMDMs at both 30 minutes and 4 hours (**Figure 2B-2D**. Citral similarly reduced DiI-oxLDL uptake in RAW264.7 cells (**Supplemental Figure 3A-3C**). Because CD36 is a major macrophage scavenger receptor for oxLDL uptake^21,38,39^, we examined its relationship to Olfr2. Confocal microscopy of unstimulated BMDMs showed sparse Olfr2 staining and a broader distribution of CD36 along the plasma membrane, with limited colocalization between the two receptors (**Figure 2E-2F**). In contrast, oxLDL treatment for 4h at 37°C induced increased surface expression and more localized distribution of Olfr2, characterized by its accumulation in discrete membrane regions exhibiting substantial overlap with CD36 (**Figure 2G-H**).

**Figure 2.**
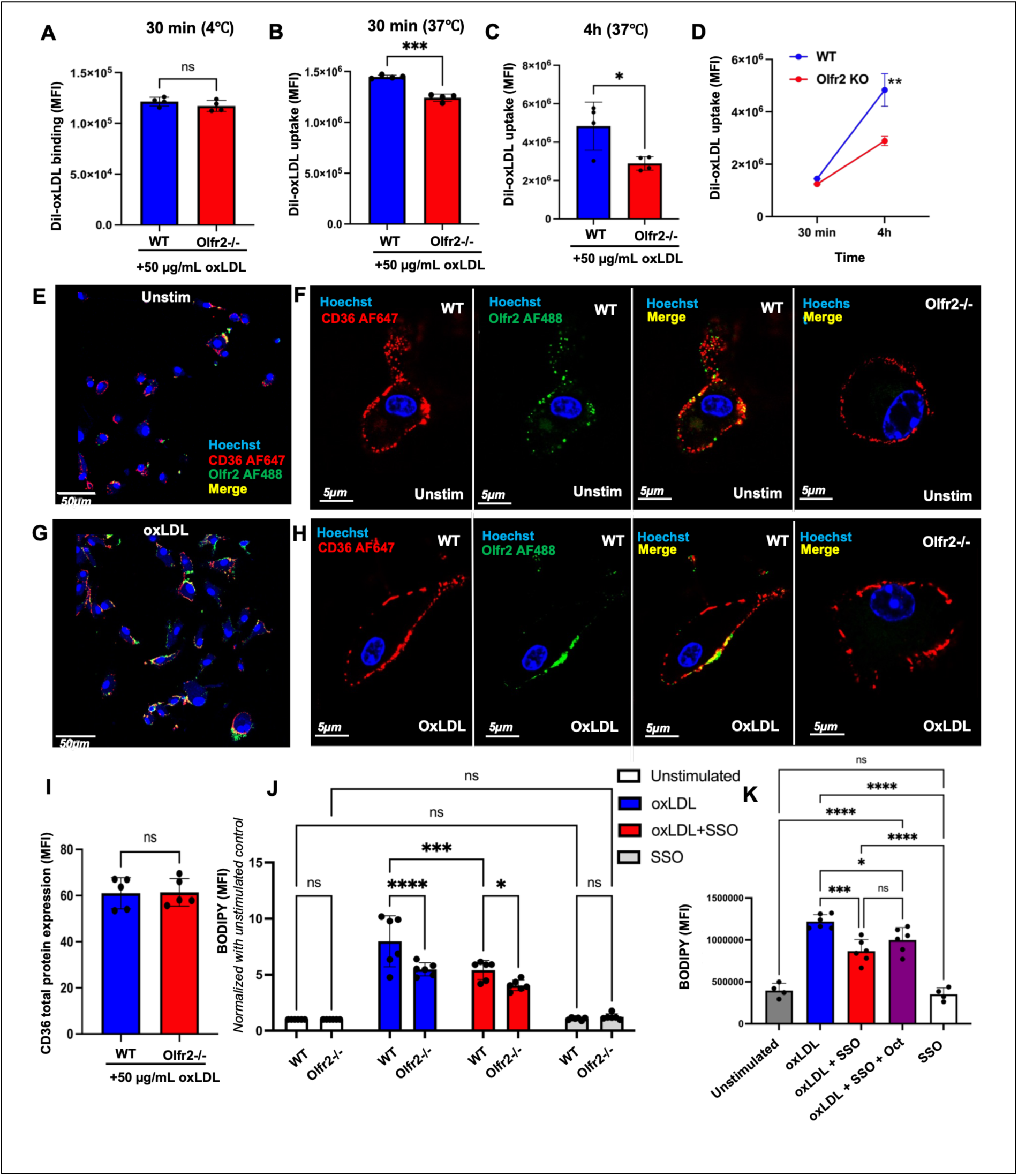
Olfr2 promotes oxLDL internalization downstream of its surface binding in a CD36-dependent manner. **(A)** DiI-oxLDL (50 μg/mL) binding to WT and *Olfr2^-/-^* BMDMs after 30 min at 4°C (n=4). **(B-C)** DiI-oxLDL (50 μg/mL) uptake by WT and *Olfr2^-/-^* BMDMs after **(B)** 30 min or **(C)** 4 hours at 37 °C (n=4). **(D)** Uptake curve representation (n=4). **(E-H)** Representative confocal microscopy images of **(E, F)** unstimulated and **(G, H)** oxLDL stimulated (50μg/mL, 4h), WT and *Olfr2^-/-^* BMDMs showing Olfr2 (Alexa Fluor 488, green), CD36 (Alexa Fluor 647, red), and nuclei (Hoechst, blue) scale bars 50µm and 5µm. **(I)** CD36 total protein abundance in WT and *Olfr2^-/-^* BMDMs after oxLDL (50 μg/mL) stimulation for 24h at 37 °C (n=4-5). **(J)** BODIPY fluorescence intensity (MFI) in WT and *Olfr2^-/-^* BMDMs pretreated with the CD36 inhibitor sulfo-N-succinimidyl oleate (SSO; 100 μM; 30 min) followed by oxLDL (50μg/mL) stimulation for 24h at 37 °C (n=6). **(K)** BODIPY fluorescence in *Olfr2^-/-^* BMDMs pretreated with SSO (100 μM; 30 min) followed by stimulation with oxLDL (50μg/mL) stimulation for 24h at 37 °C in the presence or absence of 10 μM of octanal (n=4-6). Data are presented as mean ± SEM. * p < 0.05, ** p < 0.01, *** p < 0.001. p calculated by unpaired t-test with Welch correction for A, B, C, and I; One-Way ANOVA followed by Tukey’s multiple comparisons test for K, Two-Way ANOVA followed by Tukey’s multiple comparisons for J.

Total CD36 protein abundance and *Cd36* gene expression were measured and remained unchanged between WT and *Olfr2*^−/−^ BMDMs after oxLDL exposure (**Figure 2I; Supplementary Figure 3D**). CD36 surface abundance was also unchanged in aortic macrophages from *Apoe*^−/−^*Olfr2*^−/−^ mice and from citral-treated *Apoe*^−/−^ mice compared to respective control mice (**Supplemental Figure 3E-3F**). LOX-1 protein and transcript abundance were likewise unchanged (**Supplemental Figure 3G-3H**). Reduced oxLDL uptake therefore could not be explained by lower abundance of these scavenger receptors, suggesting that Olfr2 regulates a post-binding step in the oxLDL uptake pathway. To assess whether Olfr2 signaling could modulate CD36 dependent oxLDL uptake, pretreatment with the CD36 inhibitor sulfosuccinimidyl oleate (SSO; 100 μM; 30 min) reduced oxLDL-induced lipid accumulation measured by BODIPY in WT BMDMs to levels comparable to *Olfr2*^−/−^ cells (**Figure 2J**). SSO treatment also showed a small but significant reduction in *Olfr2^-/-^* BMDMs, suggesting a possible additive effect (**Figure 2J**). Interestingly, octanal (10μM) addition did not increase oxLDL internalization in SSO treated WT BMDMs **(Figure 2K)**. This supports convergence of Olfr2 signaling with the CD36-dependent pathway.

**Figure 3.**
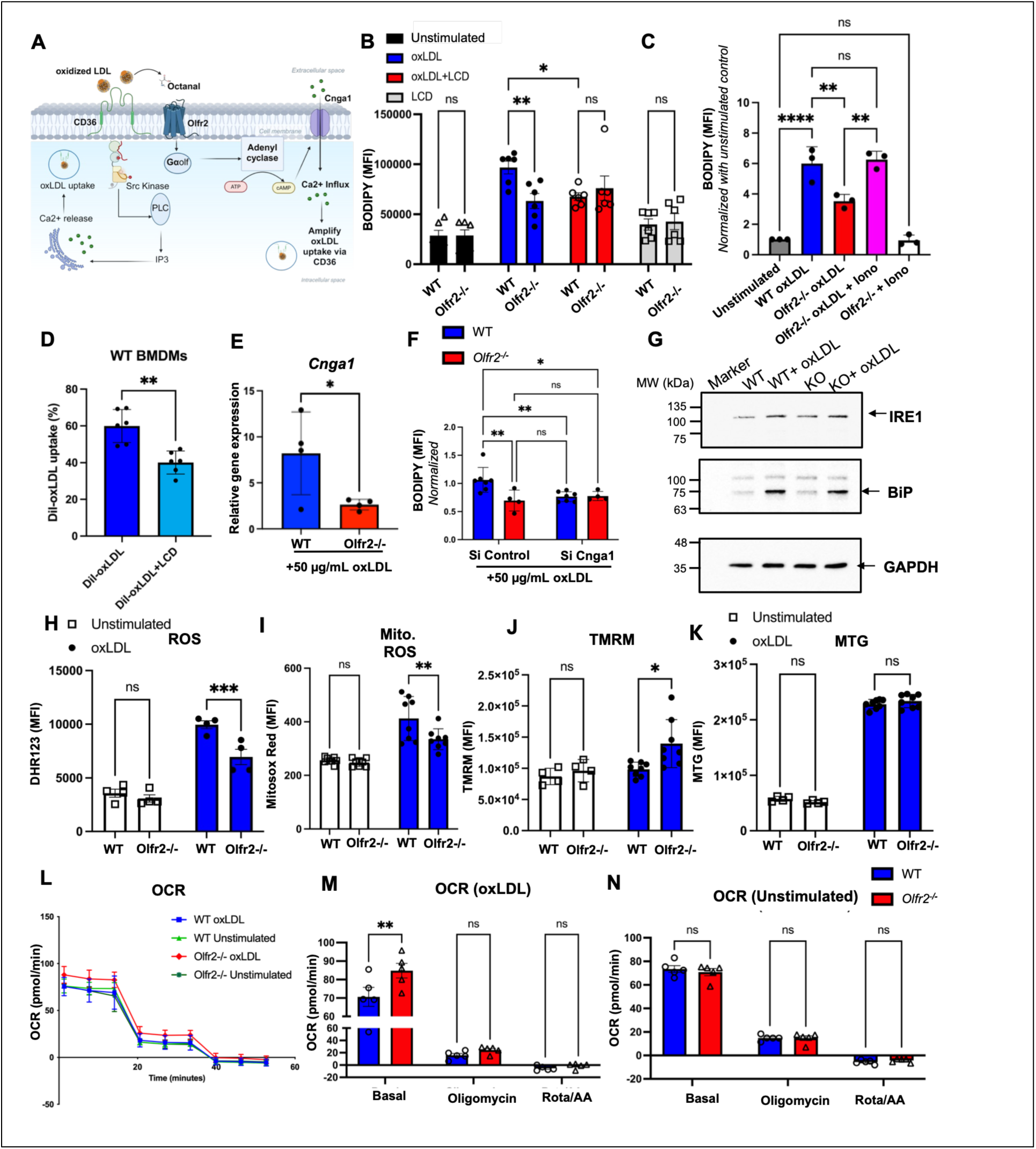
Olfr2-driven Ca^2+^ influx amplifies lipid accumulation and mitochondrial dysfunction. **(A)** Schematic diagram illustrating Olfr2-driven Ca^2+^ influx via *Cnga1* and its role in amplifying oxLDL internalization. **(B)** BODIPY fluorescence intensity in WT and *Olfr2^-/-^* BMDMs pretreated with the Ca^2+^ channel blocker L-cis-diltiazem (LCD; 100 μM, 30 min) followed by oxLDL (50 μg/mL) stimulation (n=6) for 24h at 37 °C. **(C)** BODIPY fluorescence intensity in WT and *Olfr2^-/-^* BMDMs, with Olfr2-/- BMDMs pretreated with ionomycin (100 nM, 30 min) followed by stimulation with oxLDL for 24h at 37 °C (n=3). **(D)** Dil-oxLDL uptake in WT BMDMs with and without pretreatment with LCD (100 μM, 30min) followed by stimulation with Dil-oxLDL (50 μg/mL, 4h) (n=6). **(E)** *Cnga1* gene expression in WT and *Olfr2^-/-^* BMDMs following oxLDL (50 μg/mL) stimulation for 24h at 37 °C (n=4). **(F)** BODIPY fluorescence in WT and *Olfr2^-/-^* BMDMs following Cnga1 KD and oxLDL (50 μg/mL) stimulation for 24h at 37 °C (n=4-7). **(G)** IRE1 and BiP protein abundance in WT and *Olfr2^-/-^* BMDMs stimulated with oxLDL (50 μg/mL) for 24h at 37 °C or left untreated, assessed by western blot (n=2 independent replicate). **(H)** Cellular ROS and **(I)** mitochondrial ROS in WT and *Olfr2^-/-^* BMDMs following oxLDL (50 μg/mL) stimulation (n=4-7) for 24h at 37 °C. **(J)** Tetramethylrhodamine methyl ester (TMRM) and (**K)** MitoTracker Green (MTG) fluorescence in WT and *Olfr2^-/-^* BMDMs following oxLDL (50 μg/mL) stimulation for 24h at 37 °C (n=4-7). **(L)** Oxygen consumption rate (OCR) profiles of WT and Olfr2⁻/⁻ BMDMs treated with oxLDL (50 μg/mL) or left untreated for 4 h at 37 °C (n = 5). OCR was measured using a Seahorse extracellular flux analyzer under basal conditions and following sequential injections of oligomycin and rotenone/antimycin A (Rot/AA). **(M-N)** Quantification of OCR under basal conditions and following oligomycin and Rot/AA injections in WT and *Olfr2^-/-^* BMDMs treated with **(M)** oxLDL or **(N)** left untreated. Data are presented as mean ± SEM. * p < 0.05, ** p < 0.01, *** p < 0.001. p calculated by unpaired t-test with Welch correction for D, E; One-Way ANOVA followed by Tukey’s multiple comparisons test for C; Two-Way ANOVA followed by Tukey’s multiple comparisons for B, F, H, I, J, K, M, and N.

### 3.3 Cnga1-channel signaling links Olfr2 to lipid accumulation and mitochondrial stress

Octanal binding to Olfr2 has been shown to induce intracellular Ca^2+^ signaling through cAMP and cyclic nucleotide-gated (CNG) channels^27^. CD36-dependent oxLDL internalization and foam-cell formation require Ca^2+^- and dynamin-dependent internalization^40^. We therefore tested whether CNG-channel activity could contribute to the observed Olfr2-dependend oxLDL accumulation (**Figure 3A**). Stimulation with oxLDL (50μg/mL) induced an increase in Ca^2+^ influx in WT BMDMs which was further enhanced by octanal but failed to do so in *Olfr2^-/-^* BMDMs, whereas LDL (50μg/mL) did not induce appreciable Ca^2+^ influx in WT BMDMs **(Supplementary Figure 4)**.

Pretreatment with L-cis-diltiazem (LCD, 100μM, 30 min), a CNG channel inhibitor ^41^, reduced oxLDL-induced BODIPY fluorescence in WT BMDMs and RAW264.7 cells (**Figure 3B; Supplemental Figure 5A**). On the other hand, treatment of *Olfr2^-/-^* BMDMs with the calcium ionophore ionomycin (100 nM), incubated with oxLDL (50 μg/mL), rescued lipid accumulation and restored BODIPY fluorescence to levels comparable to those in oxLDL treated WT BMDMs **(Figure 3C)**. These findings further support a role for Ca^2+^ signaling in the Olfr2 mediated oxLDL lipid accumulation. To directly assess the role of CNG channels in oxLDL uptake, we measured Dil-oxLDL (50 μg/mL, 4 h) in WT BMDMs following pretreatment with LCD (100 μM, 30 min). After incubation, surface-bound Dil-oxLDL was quenched with glycine (200 mM) as previously established ^32^. LCD pretreatment significantly reduced Dil-oxLDL uptake in WT BMDMs **(Figure 3D)**. To address the specific CNG channel driving the Olfr2-Ca^2+^ signaling we analyzed the expression of key CNG channels, and we found that OxLDL increased *Cnga1* expression more strongly in WT than in *Olfr2*^−/−^ BMDMs (**Figure 3E**).

Interestingly, siRNA-mediated knockdown (KD) of *Cnga1* in BMDMs significantly reduced oxLDL accumulation, as assessed by BODIPY staining (**Figure 3F, Supplementary Figure 5B**). These findings suggest that Cnga1 may serve as a key ion channel downstream of Olfr2 in macrophages, potentially mediating Ca^2+^ influx and contributing to Olfr2-dependent oxLDL accumulation.

Because oxLDL induces endoplasmic reticulum (ER) stress ^42^, we investigated whether Olfr2 deficiency modulates the ER stress response in BMDMs following oxLDL exposure. OxLDL induced comparable increases in the ER-resident chaperone binding immunoglobulin protein (BiP, also known as GRP78) and the unfolded protein response (UPR) sensor inositol-requiring enzyme 1 (IRE1) in WT and *Olfr2^−/−^* macrophages, suggesting that Olfr2 is dispensable for the upregulation of these ER stress-associated proteins in response to oxLDL (**Figure 3G; Supplemental Figure 5C-5F**).

To determine whether Olfr2 deficiency influences oxLDL-induced metabolic stress, we assessed oxidative stress and mitochondrial function in WT and *Olfr2^−/−^* BMDMs.

Following oxLDL exposure, *Olfr2*^−/−^ BMDMs generated less cellular and mitochondrial ROS than WT cells (**Figure 3H-3I**). They also retained greater mitochondrial membrane potential, with no difference in mitochondrial mass (**Figure 3J-3K**). Using a cell-number-normalized ATP Rate Assay by Seahorse, we further found a higher basal oxygen consumption rate (OCR) in oxLDL-treated *Olfr2*^−/−^ BMDMs, while the extracellular acidification rate (ECAR) was similar between genotypes (**Figure 3L-3N; Supplemental Figure 5G-5I**). Together, these data associate oxLDL derived Olfr2-signaling with oxidative stress and impaired mitochondrial function.

### 3.4 Olfr2 deficiency redirects oxLDL-induced macrophage transcriptional programs

To define the transcriptional response controlled by Olfr2, we performed bulk RNA sequencing of WT and *Olfr2*^−/−^ BMDMs after 24 hours of oxLDL exposure. Untreated and WSC-treated cells were included to distinguish oxLDL-specific responses from baseline genotype effects and responses to cholesterol accumulation alone.

Principal component analysis separated oxLDL-treated WT and *Olfr2*^−/−^ BMDMs, whereas untreated cells clustered more closely (**Supplemental Figure 6A**). oxLDL-treated *Olfr2*^−/−^ cells localized nearer to WSC-treated cells, consistent with attenuation of an oxLDL-specific response. Hierarchical clustering of the 100 most variable genes likewise distinguished the two oxLDL-treated genotypes (**Figure 4A**). oxLDL induced broad transcriptional changes in both genotypes, whereas WSC had a more limited effect (**Figure 4B-4C; Supplemental Figure 6B-6F**).

**Figure 4.**
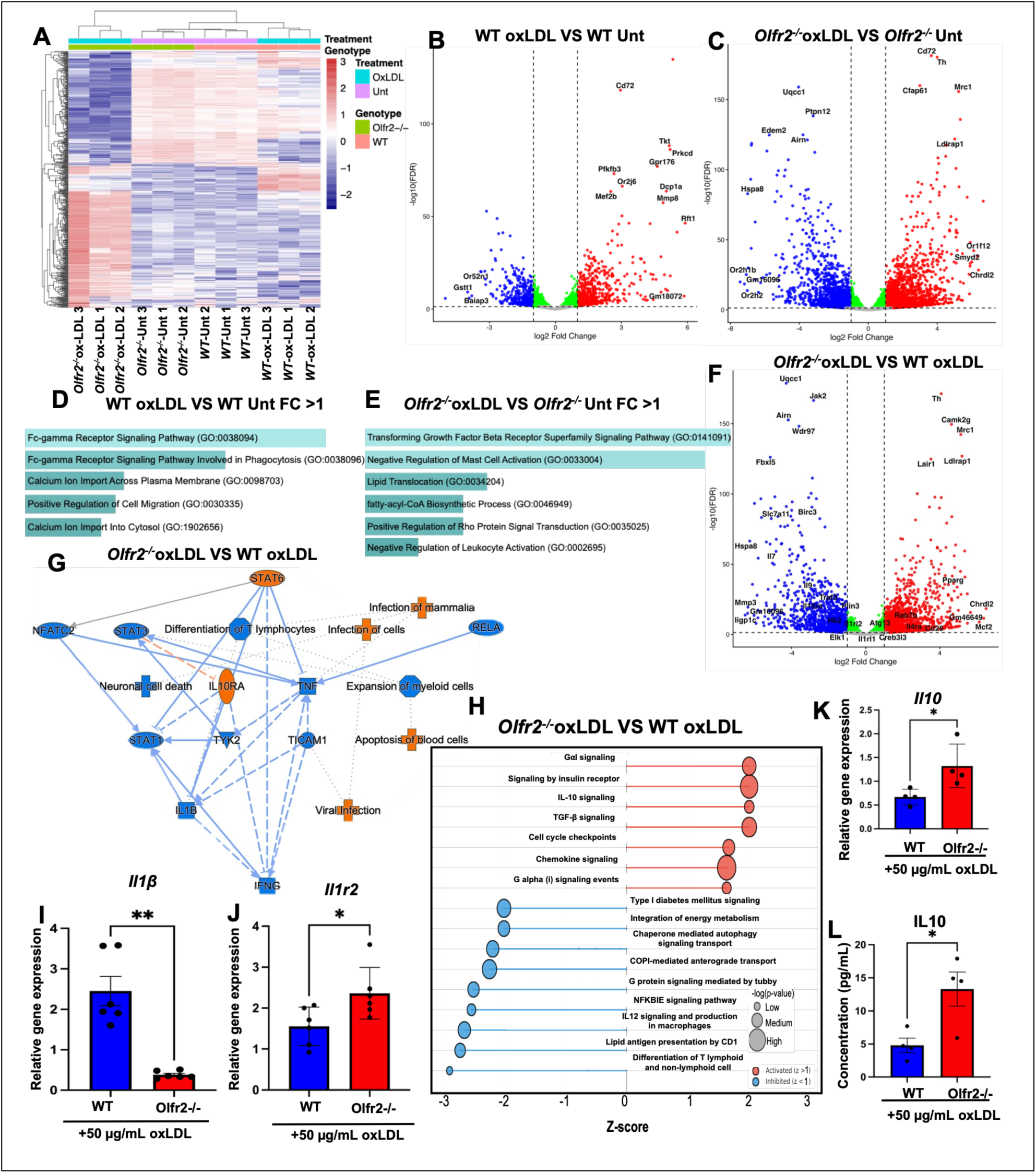
Olfr2 deficiency upregulates pro-resolving and immunoregulatory transcriptional signatures in macrophages following oxLDL stimulation. **(A)** Heatmap depicting the top 100 most variable genes in WT and *Olfr2^-/-^* BMDMs under basal and oxLDL-stimulated conditions. **(B-C)** Volcano plots showing the top upregulated and downregulated genes in oxLDL-stimulated WT **(B)** and *Olfr2^-/-^* **(C)** BMDMs compared with untreated controls. **(D–E)** Gene Ontology (GO) analysis showing pathways associated with the transcriptional profiles of oxLDL-stimulated (50 μg/mL, 24h) WT (D) and *Olfr2^-/-^* **(E)** BMDMs compared with unstimulated controls. **(F–H)** Volcano plots showing the top upregulated and downregulated genes (F) and Ingenuity Pathway Analysis (IPA) **(G–H)** of oxLDL-stimulated (50 μg/mL, 24h) *Olfr2^-/-^* BMDMs compared with WT BMDMs. **(I–J)** *Il1b* (I) and *Ilr2* (J) relative gene expression in WT and *Olfr2^-/-^* BMDMs following oxLDL (50 μg/mL) stimulation for 24h at 37 °C (n=6). (K–L) *Il10* gene expression **(K)** and IL10 cytokine release **(L)** by WT and *Olfr2^-/-^* BMDMs following oxLDL (50 μg/mL) stimulation for 24h at 37 °C (n=4) Data are presented as mean ± SEM. * p < 0.05, ** p < 0.01, *** p < 0.001. p calculated by unpaired t-test with Welch correction for I, J, K, and L.

Gene Ontology analysis showed enrichment of calcium import, Fc receptor signaling, phagocytosis, leukocyte activation, and migration pathways in oxLDL-treated WT BMDMs (**Figure 4D**). In *Olfr2*^−/−^ BMDMs, oxLDL preferentially enriched lipid translocation, and other immunoregulatory pathways (**Figure 4E**). These findings indicate qualitative remodeling rather than uniform suppression of the oxLDL response.

Direct comparison after oxLDL exposure identified extensive genotype-dependent differential expression (**Figure 4F**). *Olfr2*^−/−^ macrophages showed lower expression of genes involved in cytokine signaling, innate immune activation, matrix remodeling, and oxidative stress, including *Jak2*, *Birc3*, *Mmp3*, *Traf3*, and *Slc7a11*, together with higher expression of immunoregulatory genes such as *Mrc1* and *Il4ra*^43^.

Ingenuity Pathway Analysis further predicted reduced *NF-κB, IL-1β, TNF*, and *IFN-γ* signaling and relative enrichment of *IL-10, TGF-β*, mitochondrial, and metabolic pathways in oxLDL-treated *Olfr2*^−/−^ BMDMs (**Figure 4G-4H**).

Quantitative RT-PCR confirmed lower *Il1b* expression and higher expression of the decoy receptor *Il1r2* in oxLDL-treated *Olfr2^-/-^* BMDMs (**Figure 4I-4J**), consistent with attenuation of the oxLDL-inflammasome axis^37,44^. Moreover, *Olfr2* deficiency increased *Il10* expression and secretion of IL-10 and IL-27 after oxLDL exposure (**Figure 4K-4L; Supplemental Figure 6G**). Plasma IL-10 was also higher in high-fat diet-fed *Apoe*^−/−^*Olfr2*^−/−^ mice than in *Apoe*^−/−^ controls (**Supplemental Figure 6H**). *Nos2* expression was lower in *Olfr2*^−/−^ BMDMs (**Supplemental Figure 6I**), providing an additional marker of reduced inflammatory activation.

Together, these results show that *Olfr2* deficiency redirects the macrophage response to oxLDL toward a stress-resilient, immunoregulatory, and cholesterol-handling state while attenuating inflammasome-associated outputs.

### 3.5 OR6A2-enriched human plaque regions associate with inflammatory macrophage states

To investigate the translational relevance of Olfr2/OR6A2, we performed spatial transcriptomic profiling of a human aortic atherosclerotic specimen using the CosMx SMI 1000-plex Human Universal Panel, which provides broad coverage of immune-related genes but does not include OR6A2.

To overcome this, OR6A2 protein expression was independently assessed by immunofluorescence on an adjacent serial section, allowing spatial overlay of CosMx fields of view (FOVs) to be classified as OR6A2-positive (OR6A2+) or OR6A2-negative (OR6A2−) regions (**Figure 5A; Supplemental Figure 7A–7B**).

**Figure 5.**
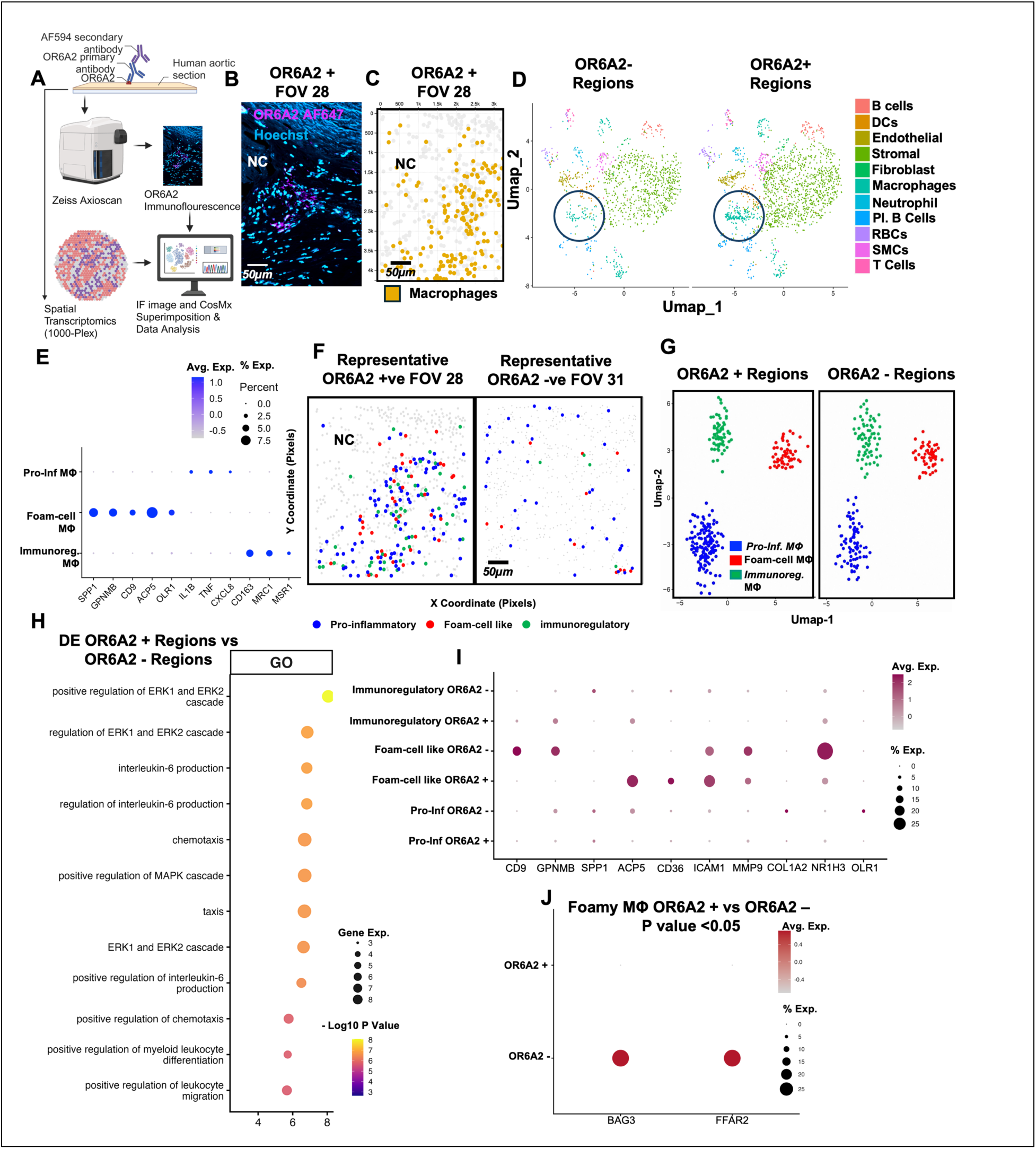
CosMx spatial transcriptomic analysis of a human atherosclerotic plaque specimen reveals enrichment of macrophages and proinflammatory signatures in OR6A2-expressing regions. **(A)** Experimental design illustrating the superimposition of OR6A2 immunohistochemistry staining with CosMx spatial transcriptomic data obtained from an adjacent serial section. **(B-C)** Representative OR6A2-positive fields of view (FOV)-28, **(B)** and macrophage transcript abundance **(C)** in FOV-28. Scale bars 50µm. **(D)** UMAP visualization showing the major cellular clusters identified in a human atherosclerotic plaque specimen. **(E)** Representative genes used to define proinflammatory, immunoregulatory, and foam cell-like macrophage phenotypes. **(F)** Abundance of pro-inflammatory, immunoregulatory, and foam cell-like macrophages in OR6A2-positive versus OR6A2-negative FOVs. Scale bar 50µm. **(G)** UMAP visualization of gene enrichment of pro-inflammatory, immunoregulatory, and foam cell-like macrophages in OR6A2-positive and OR6A2-negative regions. **(H)** Gene Ontology (GO) analysis showing enrichment of biological pathways in OR6A2-positive regions compared with OR6A2-negative regions. **(I)** Enrichment of foam cell-associated transcripts in pro-inflammatory, immunoregulatory, and foam cell-like macrophages in OR6A2-positive regions compared with OR6A2-negative regions. **(J)** Differential expression of *BAG3* and *FFAR2* in foam cell-like macrophages identified by pseudobulk analysis comparing OR6A2-positive and OR6A2-negative regions (P < 0.05) using DESeq2 anaysis.

Analysis of cellular composition revealed a higher proportion of macrophages in OR6A2+ regions, whereas major stromal and non-myeloid cell populations remained broadly comparable between region classes (**Figure 5B-5D; Supplemental Figures 7B**). To further investigate macrophage heterogeneity, we defined three transcriptionally distinct macrophage populations based on established marker combinations: proinflammatory, immunoregulatory, and foam cell-like macrophages (**Figure 5E; Supplemental Figure 8**). OR6A2+ regions showed a higher relative abundance of proinflammatory macrophages, accompanied by fewer immunoregulatory macrophages, than OR6A2− regions (**Figure 5F-5G**). Spatial mapping across individual FOVs further revealed localized accumulations of proinflammatory and foam cell-associated macrophages within OR6A2+ regions, whereas these populations appeared more sparsely distributed across several OR6A2− regions (**Supplemental Figure 9-10**). GEO analysis of macrophage transcriptional profiles across OR6A2-defined regions shows that macrophages within OR6A2+ regions exhibited enrichment of pathways involved in ERK1/2 and MAPK signaling, IL-6 production and regulation, chemotaxis, and leukocyte migration (**Figure 5H**). These transcriptional programs are consistent with an inflammatory macrophage phenotype and suggest that OR6A2-enriched plaque microenvironments are associated with increased representation of macrophages expressing inflammatory signaling and migratory programs.

We next investigated whether OR6A2 spatial enrichment was associated with differences in foam-cell macrophage phenotypes. Foam cell-like macrophages in OR6A2− regions exhibited higher expression of *BAG3, FFAR2, GPNMB, NR1H3,* and *CD9*, genes implicated in cellular stress responses, lipid metabolism, and foam-cell differentiation. In contrast, foam-cell macrophages within OR6A2+ regions showed increased expression of *CD36*, *ICAM1*, and *ACP5*, suggesting a distinct transcriptional phenotype associated with lipid uptake, cellular adhesion, and inflammatory activity (**Figure 5I-5J**). Together, these findings indicate that foam cell-like macrophages occupy transcriptionally distinct states depending on the local OR6A2 expression environment.

Finally, to investigate whether these differences were accompanied by alterations in intercellular communication, we performed ligand-receptor interaction analysis using CellChat (**Supplemental Figure 11A**). Although the overall predicted communication strength was lower in OR6A2+ regions than in OR6A2− regions (**Supplemental Figure 11B**), selected interactions involving macrophages and stromal populations were relatively enriched, including predicted MIF-CD74/CXCR4, CD74-associated, and ADGRE5-CD55 signaling (**Supplemental Figure 12**). These findings suggest a selective reorganization of intercellular communication networks within OR6A2-enriched plaque microenvironments.

### 3.6 OR6A2 silencing or pharmacological inhibition reduces lipid accumulation and inflammatory activation in human macrophages

While our spatial profiling associated OR6A2-enriched plaque regions with inflammatory macrophage states, these associations did not establish whether OR6A2 directly regulates lipid accumulation and inflammatory activation in human macrophages. We therefore tested receptor function in primary human MDMs. To do so, we silenced *OR6A2* in hMDMs with small interfering RNA (**Figure 6A**). *OR6A2* transcript and protein expression was markedly reduced relative to the nontargeting control (si Control, **Figure 6B-6C**). After oxLDL exposure, *OR6A2*-silenced hMDMs accumulated less neutral lipid by BODIPY **(Figure 6D)** and expressed less *IL1B* and *IL6*, whereas *CD36* expression was unchanged (**Figure 6E-6G**). IL-6 secretion in the supernatant was also reduced (**Figure 6H**). Citral treatment phenocopied *OR6A2* silencing by reducing lipid accumulation and inflammatory gene expression after oxLDL exposure (**Figure 6I-6L**). Thus, genetic and pharmacological perturbation of OR6A2 reproduced the murine lipid-loading phenotype in primary human macrophages. Collectively, these findings support the potential relevance of OR6A2 signaling axis in shaping macrophage oxLDL internalization and inflammatory responses in human atherosclerosis.

**Figure 6.**
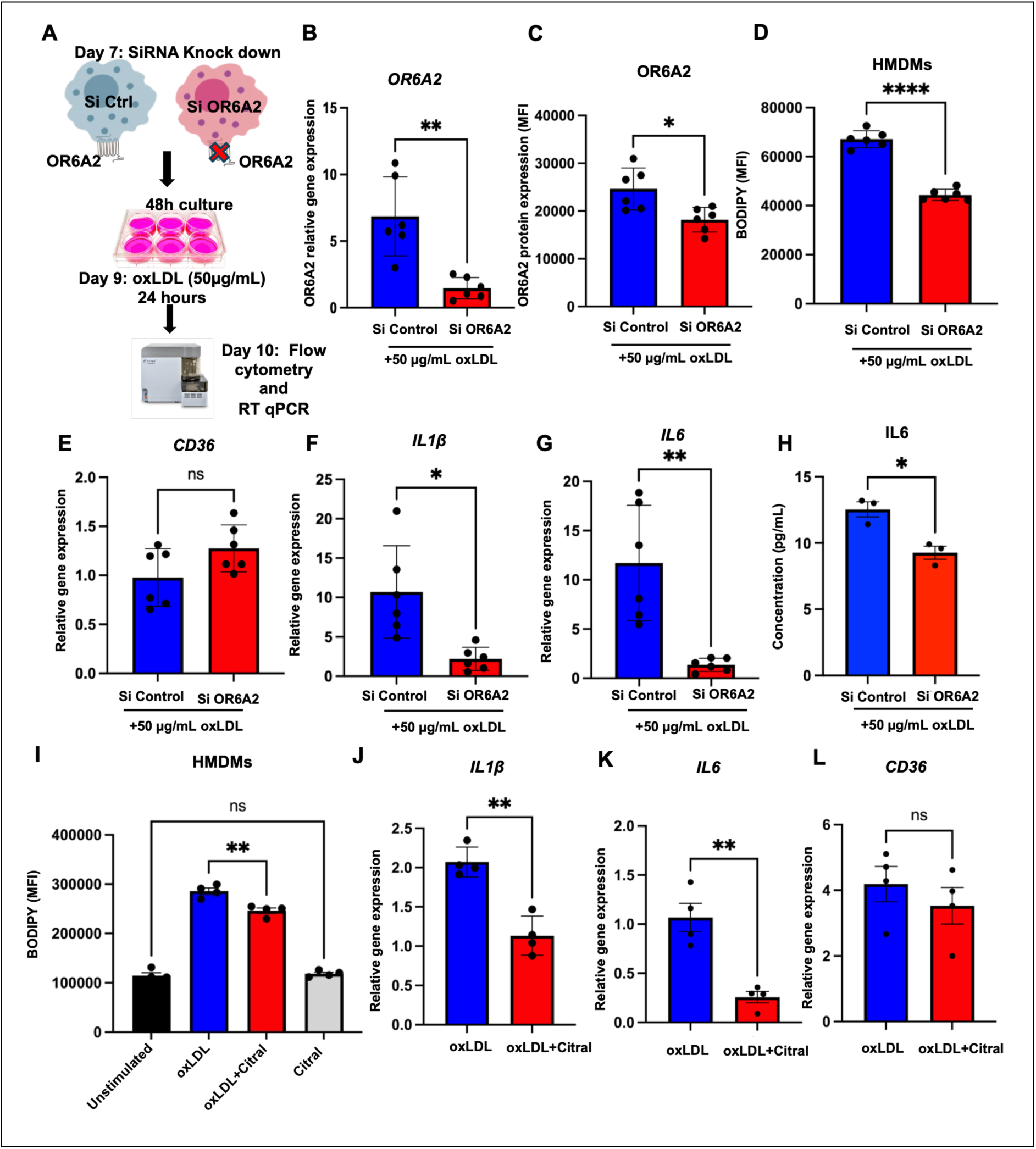
OR6A2 knockdown reduces lipid accumulation in human monocyte-derived macrophages. **(A)** Experimental design. (**B**) Confirmation of *OR6A2* gene knockdown by RT-qPCR and **(C)** protein expression (MFI) by flow cytometry in human monocyte-derived macrophages (hMDMs) transfected with control or *OR6A2-*targeting siRNA (n=6). **(D)** BODIPY fluorescence intensity in control siRNA (siControl) and *OR6A2* siRNA (siOR6A2) hMDMs following oxLDL (50μg/mL) stimulation for 24h at 37 °C (n=6). **(E)** *CD36*, **(F)** *IL-1β*, and **(G)** *IL-6* gene expression in siControl and siOR6A2 hMDMs following oxLDL (50μg/mL) stimulation for 24h at 37 °C (n=6). **(H)** IL-6 cytokine release in siControl and siOR6A2 hMDMs supernatants following oxLDL (50μg/mL) stimulation (n=4). **(I)** BODIPY fluorescence and **(J)** *IL-1β*, **(K)** *IL-6*, and **(L)** *CD36* gene expression in hMDMs pretreated with citral (50μM, 30 min), an antagonist of Olfr2/OR6A2, followed by oxLDL (50μg/mL) stimulation for 24h at 37 °C (n=4). Data are presented as mean ± SEM. * p < 0.05, ** p < 0.01, *** p < 0.001. p calculated by unpaired t-test with Welch correction for (B-H), and (J-L); One-Way ANOVA followed by Tukey’s multiple comparisons test for I.

## 4. Discussion

Atherosclerotic foam-cell formation extends beyond lipid storage; the signaling context of modified-lipoprotein uptake determines whether macrophages adapt, survive, or acquire inflammatory dysfunction^10,45^. In this study, we identify Olfr2/OR6A2 as an octanal-responsive pathway that increases oxLDL internalization and couples lipid uptake to mitochondrial stress and inflammatory reprogramming.

The selectivity of the phenotype for oxLDL provides a link between extracellular lipid oxidation and Olfr2 activation. *Olfr2* deficiency reduced lipid accumulation after oxLDL but not after acLDL or WSC. Octanal, a lipid-peroxidation product and Olfr2/OR6A2 agonist^27,31^, was present in the oxLDL, and octanal supplementation increased lipid accumulation and IL-1β release. OxLDL may therefore deliver both scavenger-receptor cargo and oxidation-derived ligands that activate a second signaling pathway, allowing macrophages to respond to the oxidative quality as well as the quantity of extracellular lipid, ultimately driving inflammasome signaling and activation.

The uptake experiments localize the Olfr2-sensitive phenotype downstream of surface binding. *Olfr2* deficiency did not alter oxLDL binding at 4°C or the abundance of CD36 and LOX-1, but it reduced intracellular DiI-oxLDL accumulation at 37°C. The stimulus-dependent colocalization of Olfr2 with CD36 further suggests potential functional crosstalk between these receptors. In addition, CD36 inhibition reduced lipid accumulation in WT cells, while producing an additional reduction in *Olfr2*^-/-^ BMDMs which may be attributable to the blockade of CD36 dependent Ca^2+^ influx such as TRPM2 ^46^. These results support convergence on a CD36-dependent post-binding process^21,38,40^.

Recent work by Hu et al. showed that oxLDL can activates Gαolf through OR6A2 and Gαs through a distinct GIV-dependent mechanism, with both pathways regulated by the G-protein chaperone Ric-8B ^47^. Although these findings implicate multiple G-protein pathways in macrophage cholesterol accumulation, their relative contributions to foam-cell formation remain incompletely defined. Our findings directly demonstrate that Olfr2/OR6A2 signaling regulates oxLDL internalization and establish the functional importance of octanal in promoting receptor-dependent lipid accumulation. Together, these observations identify a mechanism through which lipid peroxidation-derived signals contribute to macrophage foam-cell formation beyond their established role in inflammatory activation.

This model connects Olfr2 to the established relationship between CD36-mediated uptake and sterile inflammation. CD36-dependent internalization of oxLDL can promote intracellular cholesterol crystallization, lysosomal injury, and NLRP3 activation^37^, and oxidized phospholipids can drive additional CD36-dependent inflammatory responses^48,49^. Our data suggest that Olfr2 amplifies this axis by increasing oxLDL internalization while generating CNG-channel-associated signaling and oxidative stress. The lower IL-1β response in *Olfr2^-/-^* macrophages is consistent with this model and with our previous demonstration of octanal-induced Olfr2-NLRP3 signaling^27^.

Olfr2-dependent oxLDL loading was accompanied by mitochondrial dysfunction. After oxLDL exposure, *Olfr2*^−/−^ BMDMs generated less cellular and mitochondrial ROS, maintained higher membrane potential, and showed higher oxygen consumption without changes in mitochondrial mass or extracellular acidification. Because mitochondrial ROS can promote NLRP3 activation^50^, preservation of mitochondrial function provides a plausible link between reduced lipid flux and lower inflammatory output. Unchanged BiP and IRE1 abundance argues against a broad difference in these endoplasmic reticulum stress markers under the tested conditions.

CNG-channel activity is proposed as a candidate intermediate between Olfr2 activation and oxLDL uptake. Previous work established CNG-channel-dependent Ca^2+^ responses downstream of Olfr2^27^, and CD36-dependent foam-cell formation can require Ca^2+^- and dynamin-dependent internalization^40^. Here, oxLDL-induced Ca^2+^ influx was attenuated in *Olfr2^-/-^* macrophages. L-cis-diltiazem reduced DiI-oxLDL uptake following extracellular fluorescence quenching, while L-cis-diltiazem and *Cnga1* KD reduced lipid accumulation. Furthermore, ionomycin restored oxLDL-induced lipid accumulation in *Olfr2^-/-^* macrophages. Together, these findings support a contribution of CNG-channel-associated Ca^2+^ signaling to oxLDL uptake and foam-cell formation.

The transcriptomic data show that Olfr2 changes the quality of the response to oxLDL. *Olfr2* deficiency reduced inflammatory and stress-response pathways while enriching immunoregulatory, mitochondrial, and cholesterol-handling pathways. Increased IL-10, IL-27, and reduced *Nos2* indicate preservation of immunoregulatory functions. This extends our identification of Olfr2-positive macrophages as inflammatory foam cells^30^ and is consistent with human evidence that lipid-associated macrophages can transition toward inflammatory states according to local signals^19^. Supporting this concept, octanal levels were significantly elevated in atherosclerotic aortas from *Apoe^-/-^* mice compared with WT controls, suggesting that increased local ligand availability may further amplify Olfr2-dependent inflammatory responses and foam cell formation. Conservation in human macrophages increases the translational relevance of the pathway.

OR6A2-enriched regions contained more macrophages, more proinflammatory macrophage states, and enrichment of ERK/MAPK, IL-6, chemotaxis, and leukocyte-migration programs. Foam macrophages in these regions favored lipid uptake, adhesion, and inflammatory genes, whereas OR6A2-low regions favored lipid handling and metabolic adaptation. This is in concordance with the *in vitro* and *in vivo* experiments, which support biological relevance but do not establish that OR6A2 caused the regional differences in humans. Predicted communication networks were selectively remodeled rather than globally increased in OR6A2-enriched regions. Total predicted communication strength was lower, but selected macrophage-stromal axes, including MIF-CD74/CXCR4 and ADGRE5-CD55, were relatively enriched. These predictions identify testable pathways through which OR6A2-associated macrophages may interact with neighboring vascular and stromal cells. However, the spatial data provide tissue-level context but should be interpreted as associative.

Functionally, *OR6A2* silencing in hMDMs reduced oxLDL-induced lipid accumulation, *IL1B* and *IL6* expression, and IL-6 secretion without reducing *CD36*; citral produced a similar phenotype. These orthogonal interventions support a receptor-dependent effect, although more selective OR6A2 antagonists will be needed for therapeutic development. Taken together, the data support a model in which oxLDL provides both CD36 cargo and oxidation-derived Olfr2 ligands. Olfr2-associated CNG-channel signaling increases oxLDL internalization efficiency, and the resulting lipid flux and oxidative stress promote mitochondrial dysfunction and inflammasome-associated inflammatory output. In the absence of Olfr2/OR6A2, macrophages retain greater mitochondrial function and adopt cholesterol-handling and immunoregulatory programs.

In conclusion, Olfr2/OR6A2 amplifies the transition from oxidized-lipid exposure to inflammatory foam-cell activation. Selectively disrupting this pathway may offer a strategy to reduce pathological macrophage lipid uptake and inflammation without broadly suppressing scavenger-receptor expression

## Funding

This work was supported by the American Heart Association Career Development Award (941152) and Bridge Career Development Award (26BCDA1622755), both awarded to M.O., and by Augusta University start-up funds. American Heart Association Postdoctoral Fellowship (25POST1191941) to S.R. The work is also supported by the National Institutes of Health R01HL164460 to Y.C.

## Acknowledgements

We acknowledge the support and contribution of the Integrated Genomics Core Shared Resources at the Georgia Cancer Center, Augusta University (RRID: SCR_026483). We thank the Augusta University (AU) Georgia Cancer Center Flow and Mass Cytometry Core Facility (RRID: SCR_025747) for the acquisition of flow cytometry data. We also thank Augusta University Medical College of Georgia Cell Imaging Core Facility (RRID:SCR_026799) for the acquisition of confocal imaging data.

During the preparation of this manuscript, we used ChatGPT version 6.2 solely for proofreading. No images or data were generated using AI.

## Conflict of interest

None

## Authors Contribution

M.O. conceived and designed the study. A.I. led the experimental work, coordinated the research activities, performed experiments, analyzed and interpreted the data, and prepared the original manuscript draft. A.I., R.U., M.Z., Q.L., S.P., R.K., N.R., Z.W., and M.O. contributed to data collection, analysis, and interpretation. S.R., A.R., Y.C., L.G., C.S., and A.Y. contributed to data interpretation. M.O. supervised the study and acquired funding. All authors contributed to reviewing and editing the manuscript and approved the final version.

## Notes

### Competing Interest Statement

The authors have declared no competing interest.

