## Supplemental Material for "Olfr2/OR6A2-Dependent Ca^2+^ Signaling Promotes oxLDL Internalization and Inflammatory Foam-Cell Reprogramming"

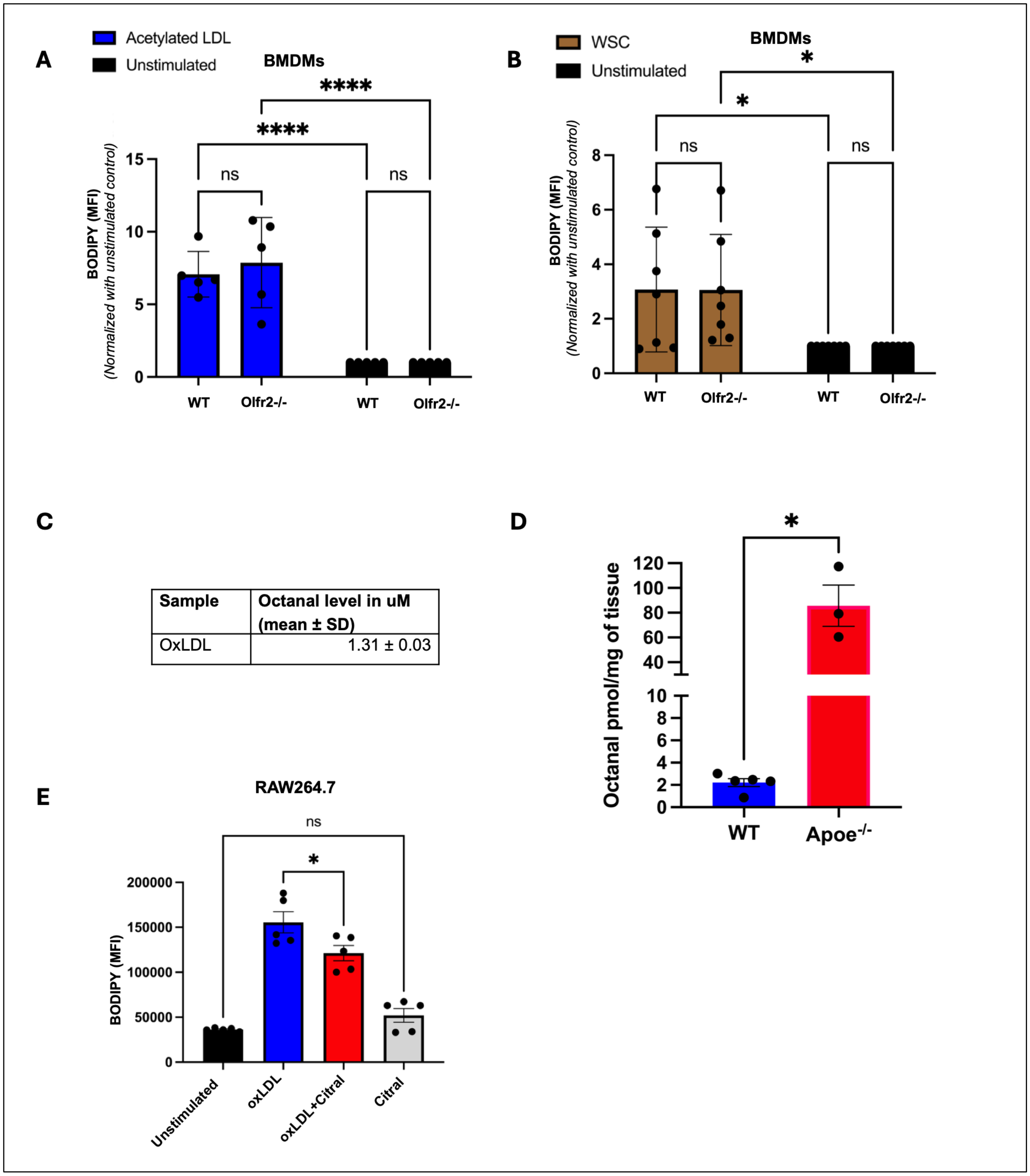


| Sample | Octanal level in uM (mean ± SD) |
| --- | --- |
| OxLDL | 1.31 ± 0.03 |

**Figure S1. Olfr2 and octanal regulates macrophage lipid accumulation.** (**A-B)** BODIPY fluorescence intensity in WT and $Olfr2^{-/-}$ bone marrow-derived macrophages (BMDMs) following stimulation with acetylated LDL (50μg/mL, **A**) or water-soluble cholesterol (WSC, 20μg/mL, **B**) for 24h at 37 °C (n=5-7). **(C)** Octanal level in oxLDL measured by mass spectrometry (n=4). **(D)** Octanal levels in WT and $Apoe^{-/-}$ mice aorta measured by mass spectrometry (n=4). **(E)** BODIPY fluorescence in RAW264.7 cells pretreated with citral (50 µM, 30 min) followed by oxLDL (50 µg/mL) stimulation for 24h at 37 °C (n=5). Data are presented as mean ± SEM. * $P < 0.05$, ** $P < 0.01$, *** $P < 0.001$, **** $P < 0.0001$. p calculated by unpaired t-test with Welch correction for D; One-Way ANOVA followed by Tukey's multiple comparisons test for E; and Two-Way ANOVA followed by Tukey's multiple comparisons for A, and B.

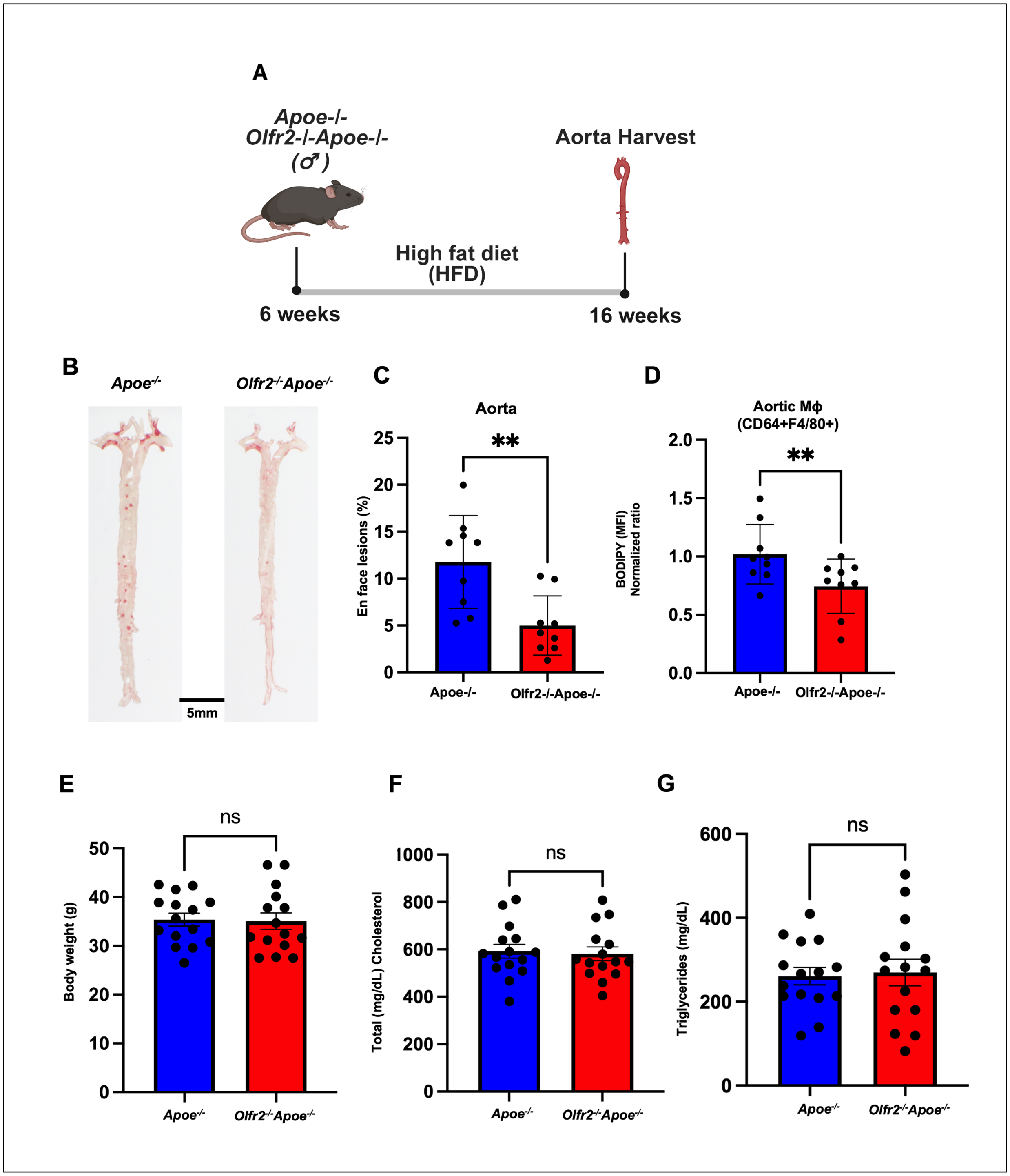

**Figure S2. Olfr2 deletion in vivo reduces plaque formation as well as lipid accumulation is aortic macrophages in mice without altering body weight and plasma lipid levels.** Experimental setup **(A)**, representative Sudan IV-stained images of pinned aortas (scale bar 5mm) **(B)**, En face lesion quantification **(C),** and BODIPY fluorescence in CD64+F4/80+ aortic macrophages **(D),** Body weight **(E)**, Plasma total cholesterol **(F)** and triglyceride **(G)** levels in $Apoe^{-/-}$ and $\text{Olfr2}^{-/-}Apoe^{-/-}$ male mice (n=9-15 per group) fed a high-fat diet (HFD) for 10 weeks. Data are presented as mean ± SEM. * $p < 0.05$, ** $p < 0.01$. p calculated by unpaired t-test with Welch correction for (C-G).

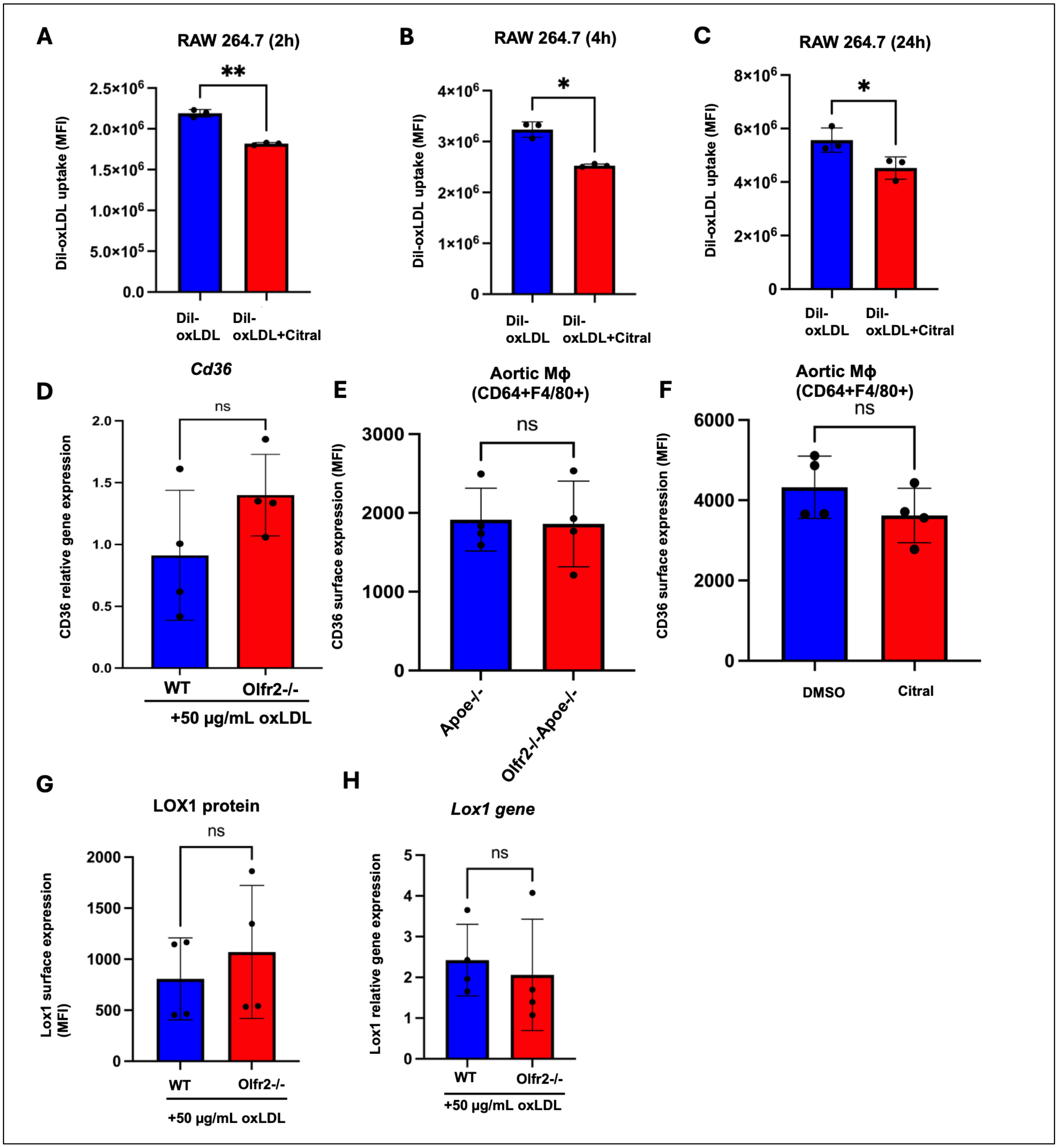


**Figure S3. Dil-oxLDL uptake in RAW264.7 cells and scavenger receptor expression.** **(A-C)** Dil-oxLDL uptake, measured as mean fluorescence intensity (MFI), after 2 hours **(A)**, 4 hours **(B)**, and 24 hours **(C)** in RAW264.7 cells pretreated with citral (50 µM, 30 min) followed by stimulation with Dil-oxLDL (50 µg/mL) (n=3). **(D)** CD36 relative gene expression in WT and Olfr2-/- BMDMs after stimulation with oxLDL (50 µg/mL) for 24h at 37°C. (n=4). **(E-F)** CD36 surface expression in aortic macrophages of $Apoe^{-/-}$ and $Olfr2^{-/-}Apoe^{-/-}$ mice (M) fed a HFD for 10 weeks **(E)** and $Apoe^{-/-}$ mice (F) fed a HFD for 8 weeks and injected with vehicle or citral (10 mg/kg) intraperitoneally **(F)** for 4 weeks every $3^{rd}$

day starting after 4 weeks on HFD (n=4)**. (G-H)** LOX-1 surface protein **(G)** and gene **(H)** expression in WT and $Olfr2^{-/-}$ BMDMs following oxLDL (50μg/mL) stimulation for 24h at 37 °C (n=4). Data are presented as mean ± SEM. * $p < 0.05$, ** $p < 0.01$. p calculated by unpaired t-test with Welch correction for A-H.

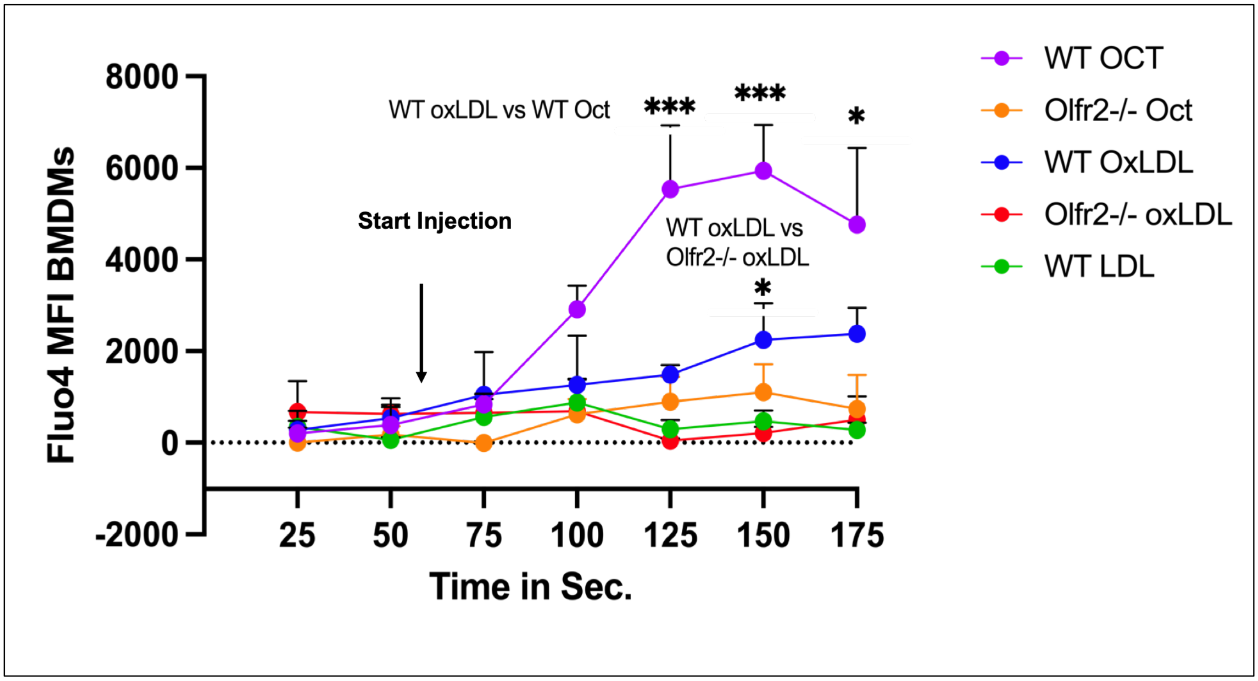


**Figure S4: Olfr2 regulates macrophage $Ca^{2+}$ influx.** $Ca^{2+}$ influx in WT and $Olfr2^{-/-}$ macrophages stimulated with oxLDL (50μg/mL), octanal (10 μM), and LDL (50 μg/mL) (n=4). Data are presented as mean ± SEM. * $p < 0.05$, ** $p < 0.01$, *** $p < 0.001$. p calculated by Two-Way ANOVA followed by Tukey's multiple comparisons.

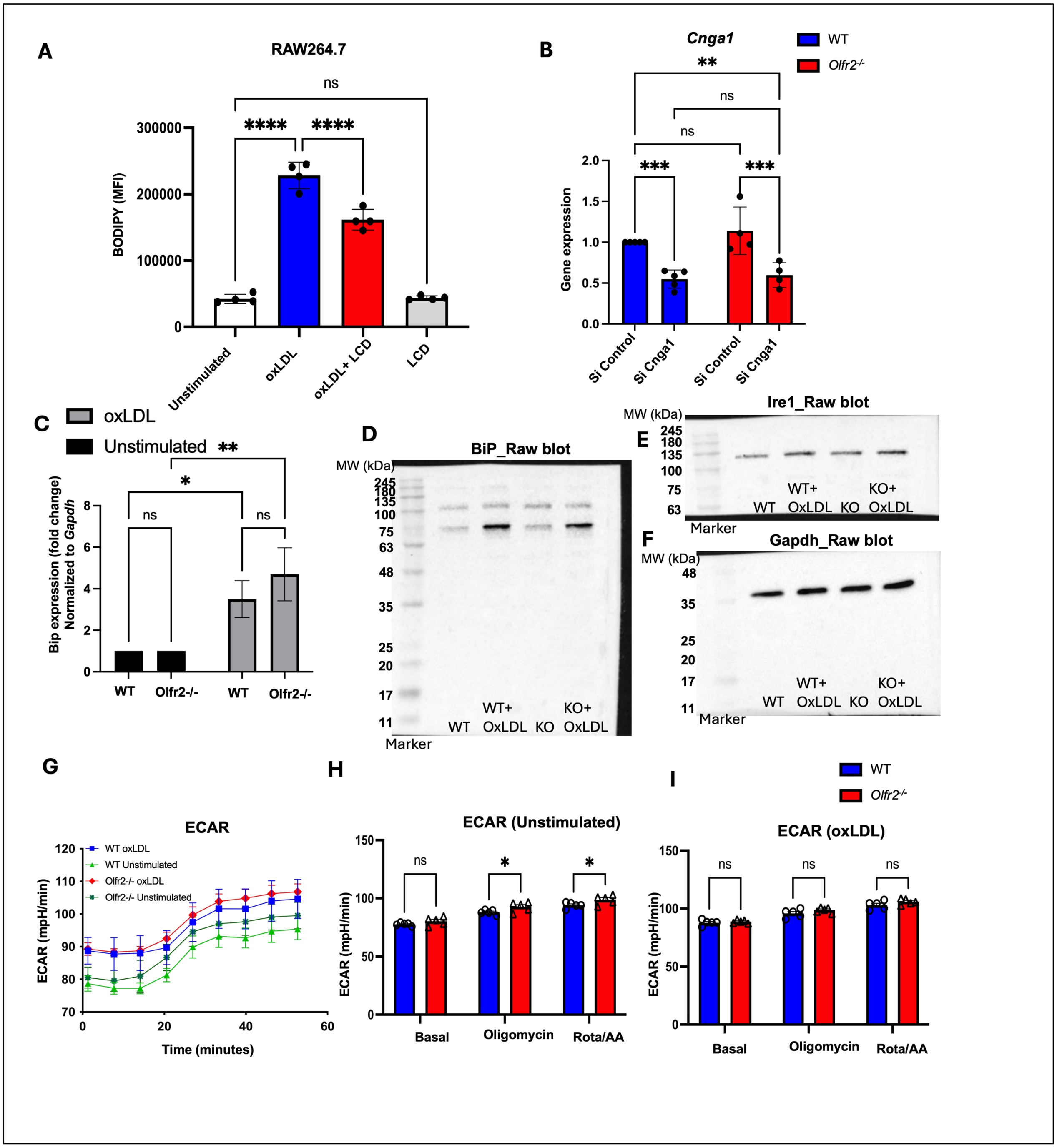



**Figure S5: Olfr2 modulates macrophage lipid handling and ER stress.** **(A)** BODIPY fluorescence in RAW264.7 cells pretreated with LCD (100 µM, 30 min) followed by oxLDL (50 µg/mL) stimulation for 24h at 37 °C (n=4). **(B)** *Cnga1* gene KD confirmation in WT and $Olfr2^{-/-}$ BMDMs by RT-qPCR (n=4-5). **(C)** Quantification of BiP protein expression in WT and $Olfr2^{-/-}$ BMDMs following oxLDL stimulation (50 µg/mL) for 24 hours, normalized to GAPDH (n=2). **(D-F)** Representative raw western blots images showing BiP **(D)**, IRE1 **(E)**, and GAPDH **(F)** protein expression. **(G-I)** Real-time extracellular acidification rate (ECAR) kinetic curves **(G)**, unstimulated **(H)**, and ECAR values following oxLDL stimulation (50 µg/mL) **(I)** in WT and $Olfr2^{-/-}$ bone marrow–derived macrophages (BMDMs) for 4 hours (n=5). Data are presented as mean ± SEM. * $p < 0.05$, ** $p < 0.01$, *** $p < 0.001$, **** $p < 0.0001$. p calculated by One-Way ANOVA followed by Tukey's multiple comparisons for A; Two-Way ANOVA followed by Tukey's multiple comparisons for B, C, H, I. Panel G presents the ECAR kinetic profiles.

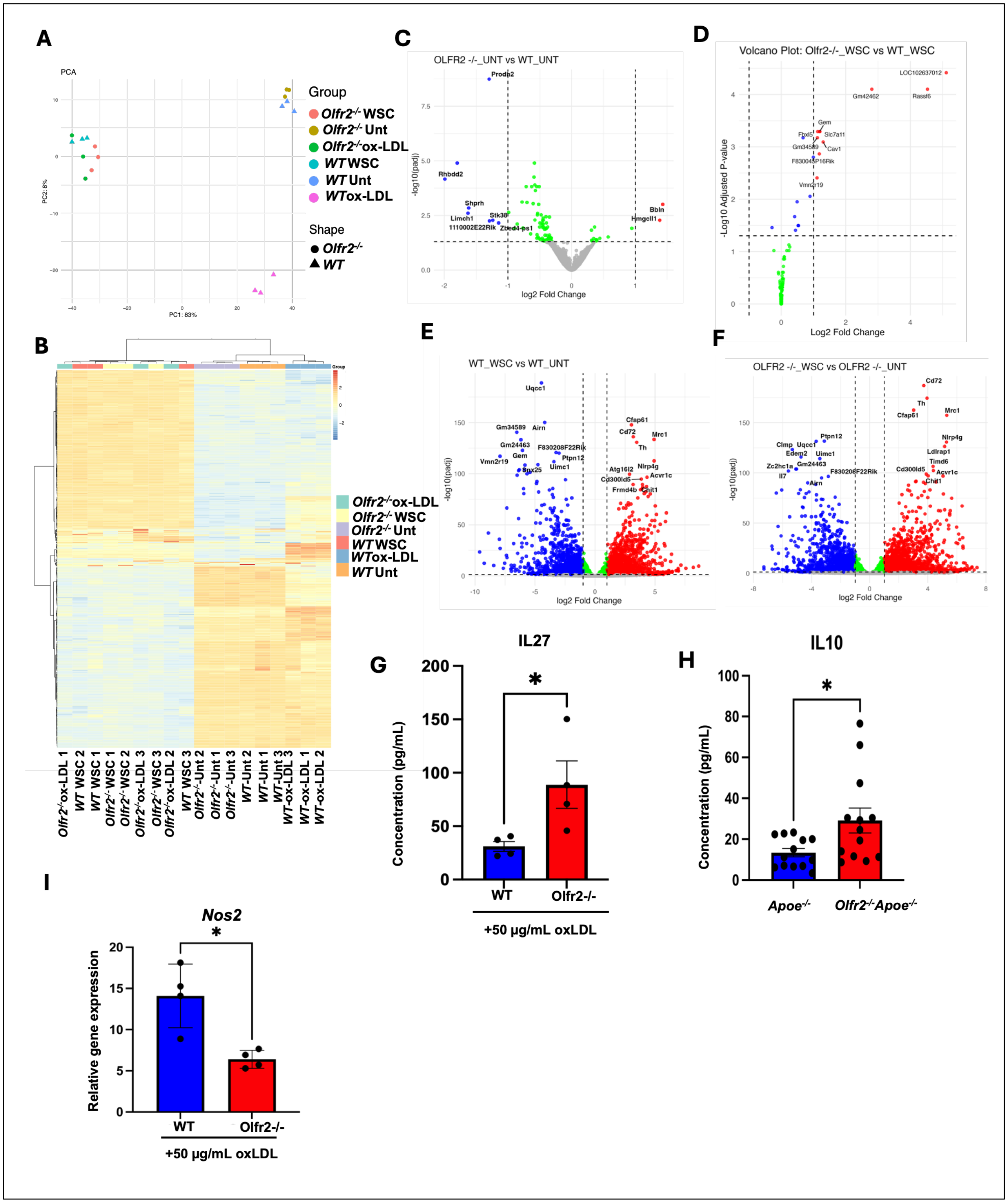


**Figure S6. Transcriptomic profiling and relative gene expression analysis in WT and $Olfr2^{-/-}$ BMDMs following stimulation with oxLDL or WSC. (A)** Principal component analysis (PCA) of WT and $Olfr2^{-/-}$ bone marrow–derived macrophages

(BMDMs) following stimulation with oxLDL (50 µg/mL; 24 hours), water-soluble cholesterol (WSC; 20 µg/mL; 24 hours), or untreated. **(B)** Heatmap showing the top 500 differentially expressed genes in WT and $Olfr2^{-/-}$ BMDMs following stimulation with oxLDL, WSC, or untreated. **(C-F)** Volcano plots showing differentially expressed genes in untreated $Olfr2^{-/-}$ BMDMs compared with untreated WT BMDMs **(C)** and WSC-stimulated $Olfr2^{-/-}$ BMDMs compared with WSC-stimulated WT BMDMs **(D),** WSC-stimulated WT BMDMs and untreated BMDMs **(E)**, and WSC-stimulated $Olfr2^{-/-}$ BMDMs compared with untreated $Olfr2^{-/-}$ BMDMs **(F)** (n=3). **(G-H)** IL27 **(G)**, and IL10 **(H)** cytokine release in supernatant by WT and $Olfr2^{-/-}$ BMDMs following stimulation with oxLDL (50 µg/mL; 24 hours) (n=4). Relative *Nos2* gene expression **(I)** in WT and $Olfr2^{-/-}$ BMDMs following stimulation with oxLDL (50 µg/mL; 24 hours) (n=4). Data are presented as mean ± SEM. * $p < 0.05$, ** $p < 0.01$, *** $p < 0.001$. p calculated by unpaired t-test with Welch correction for G-I.

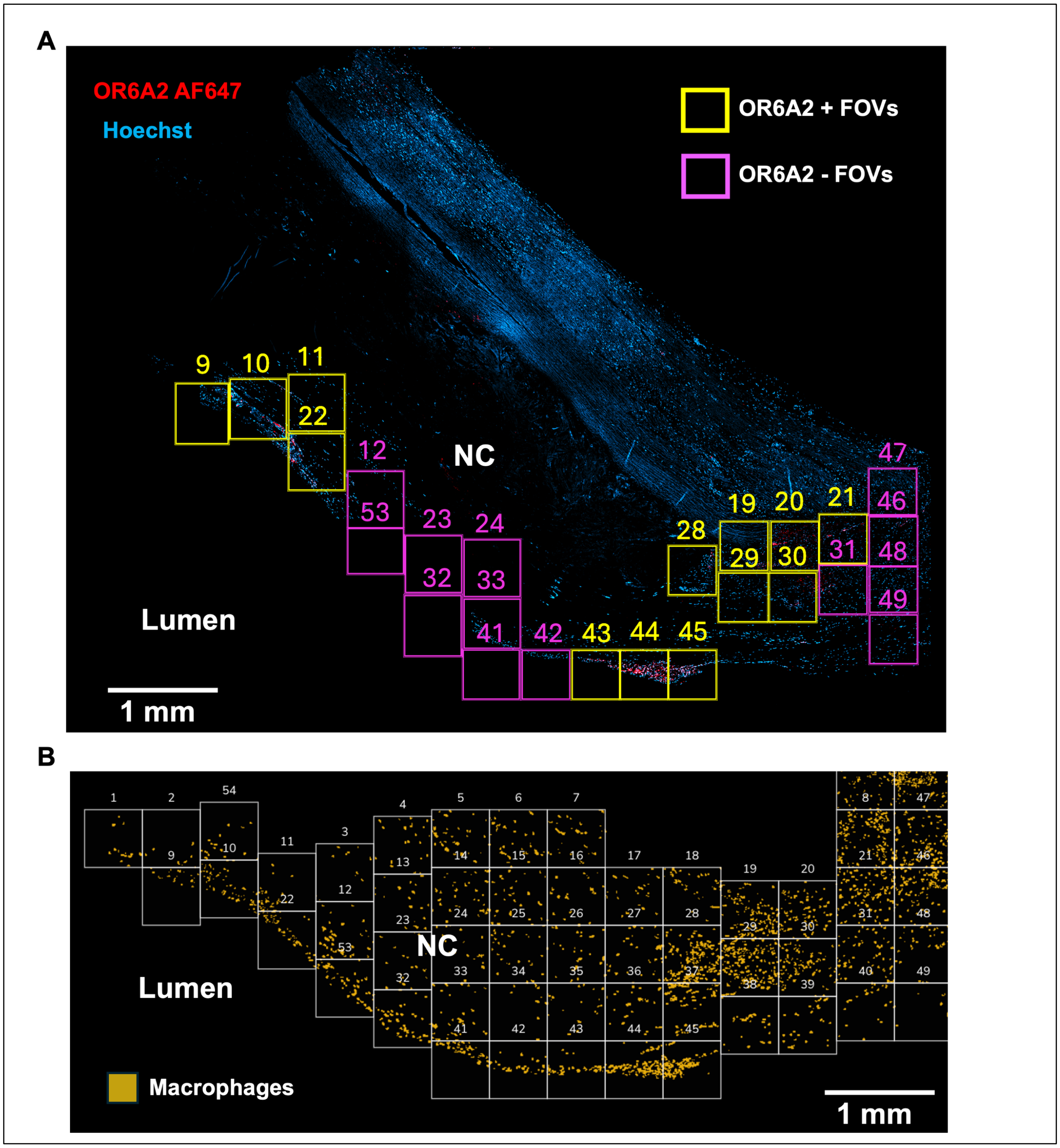


**Figure S7. OR6A2 immunohistochemistry and macrophage transcript abundance in a human atherosclerotic plaque specimen. (A)** Representative OR6A2-positive and OR6A2-negative fields of view (FOVs) in a human atherosclerotic plaque specimen stained for OR6A2 by immunohistochemistry. **(B)** Macrophage transcript abundance in OR6A2-positive and OR6A2-negative FOVs assessed by CosMx spatial transcriptomics (n=1). Scale bar 1 mm.

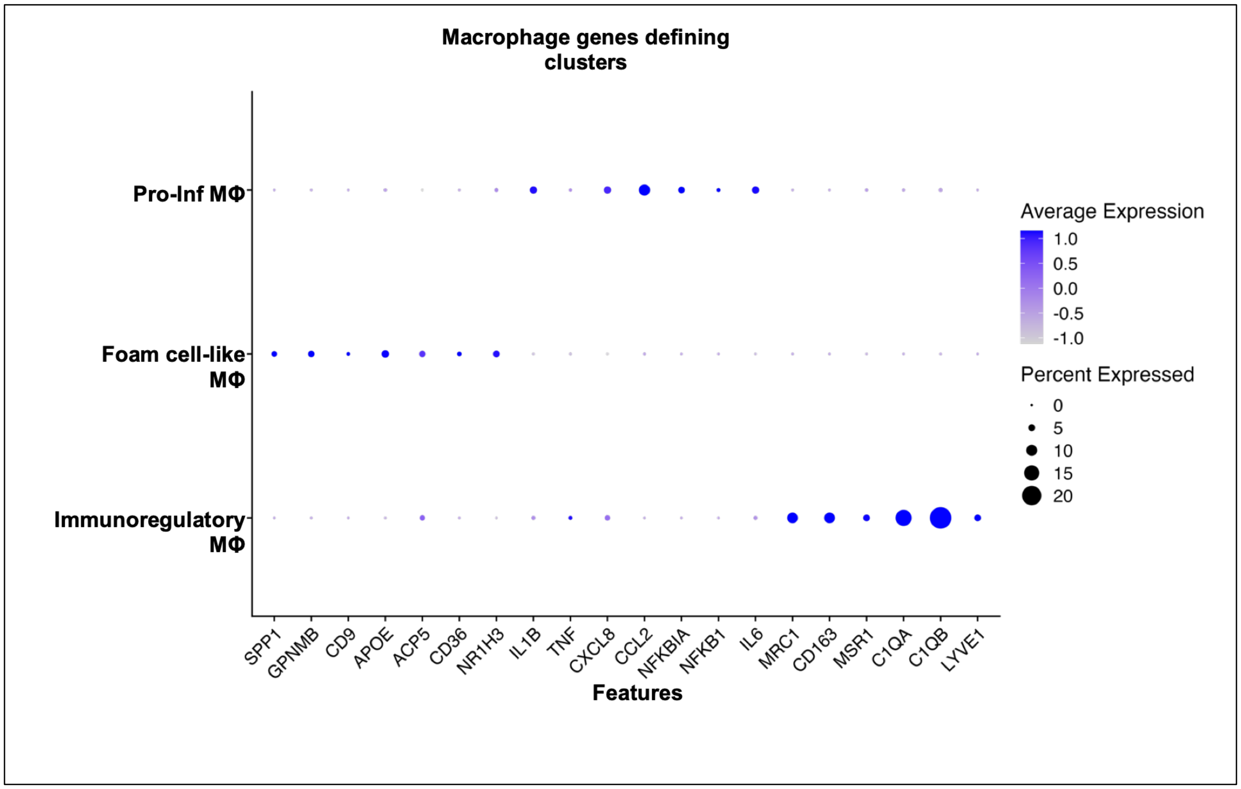


**Figure S8. Cellular clusters and macrophage subtype markers identified in human atherosclerotic plaque.** Marker genes and their expression used to define proinflammatory, immunoregulatory, and foam cell-like macrophage clusters (n=1 human plaque specimen).

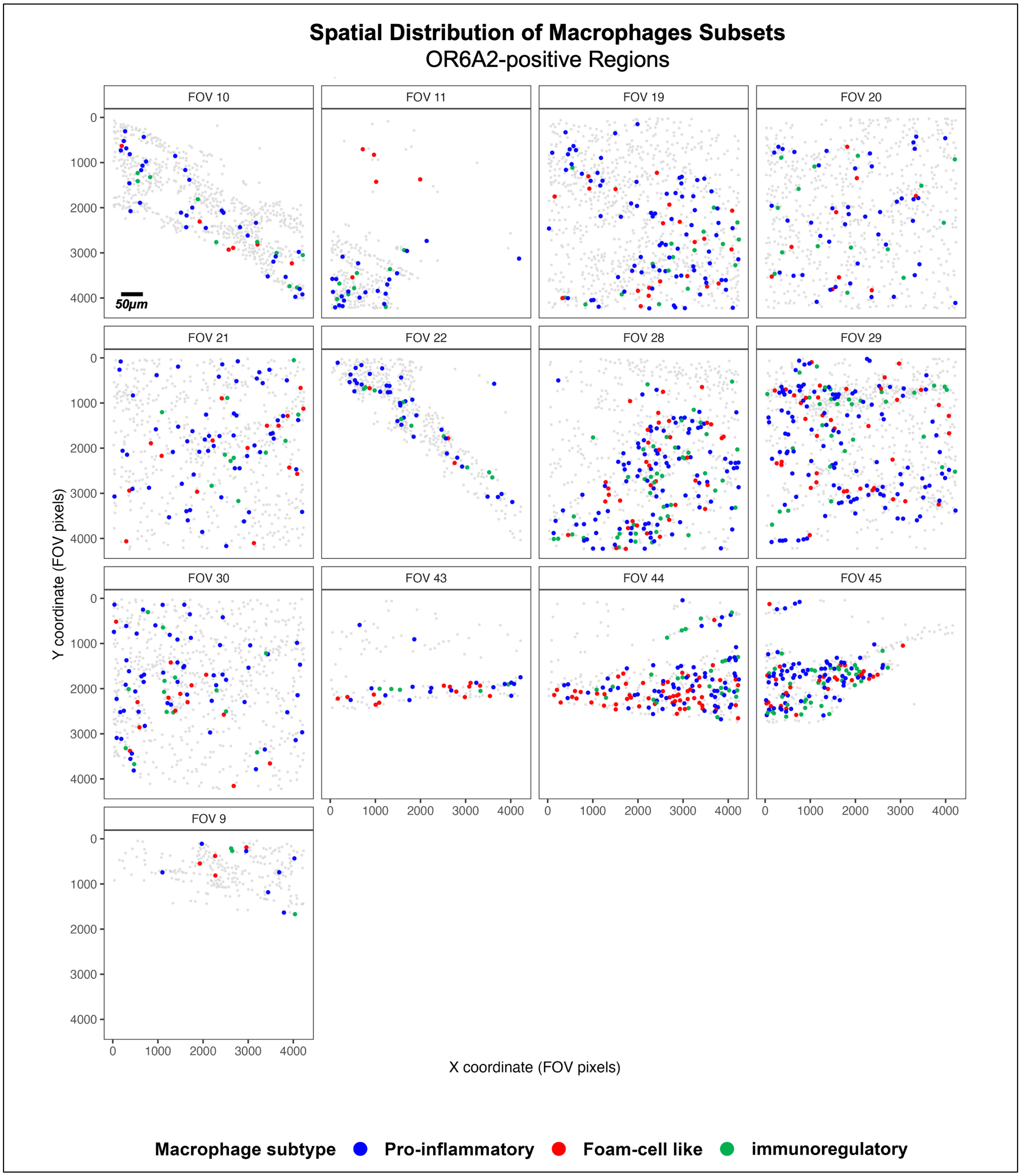



**Figure S9. Spatial distribution of macrophage subsets in OR6A2-positive FOVs**. Macrophages subsets are identified as; pro-inflammatory transcriptional macrophage phenotype (blue circles), immunoregulatory transcriptional macrophage phenotype (green circles), and foam-cell like transcriptional macrophage phenotype (red circles) (n=1). Scale bar 50 µm.

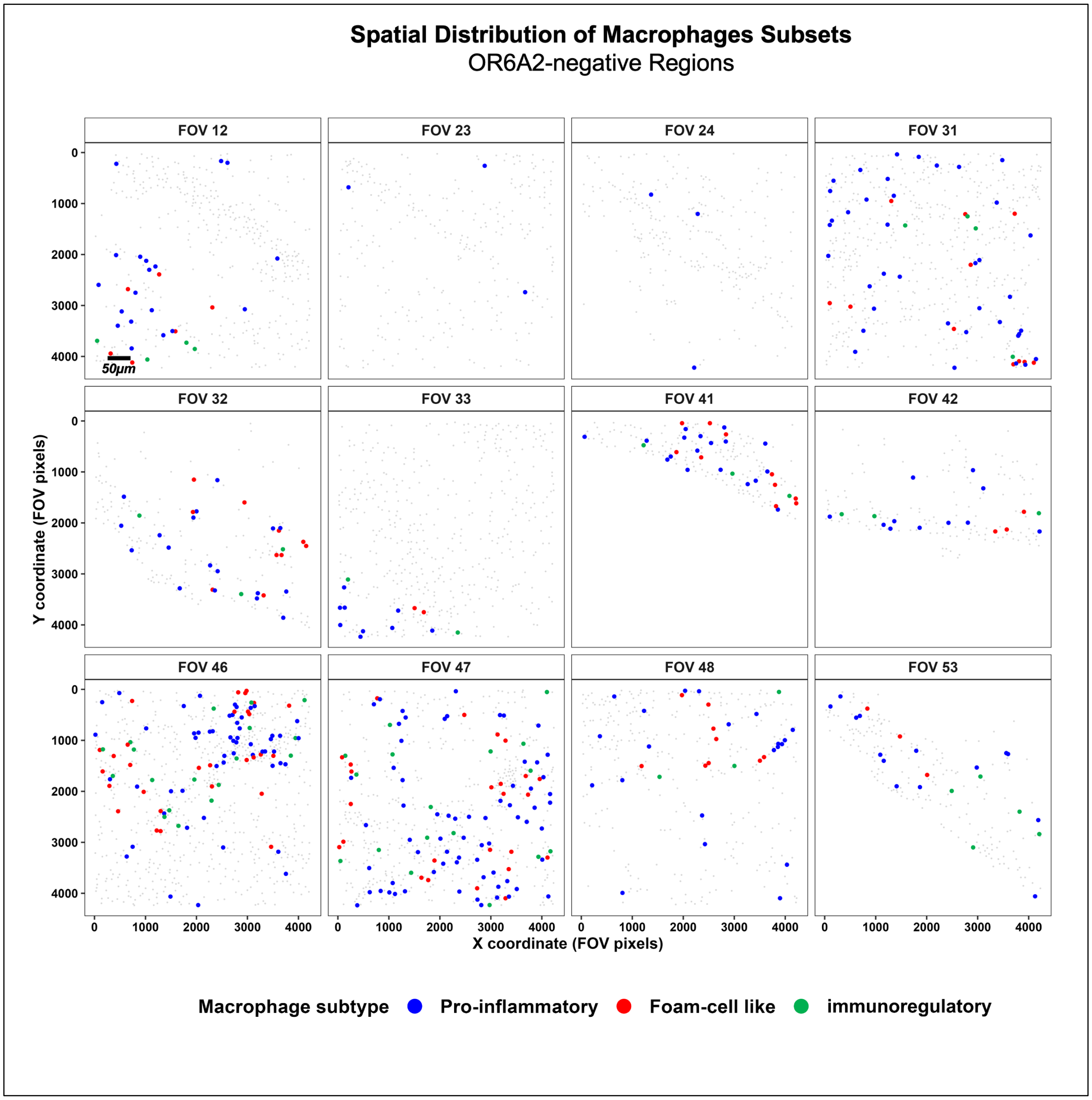


**Figure S10. Spatial distribution of macrophage subsets in OR6A2-negative FOVs.** Macrophages subsets are identified as; pro-inflammatory transcriptional macrophage phenotype (blue circles), immunoregulatory transcriptional macrophage phenotype (green circles), and foam-cell like transcriptional macrophage phenotype (red circles) (n=1). Scale bar 50μm.

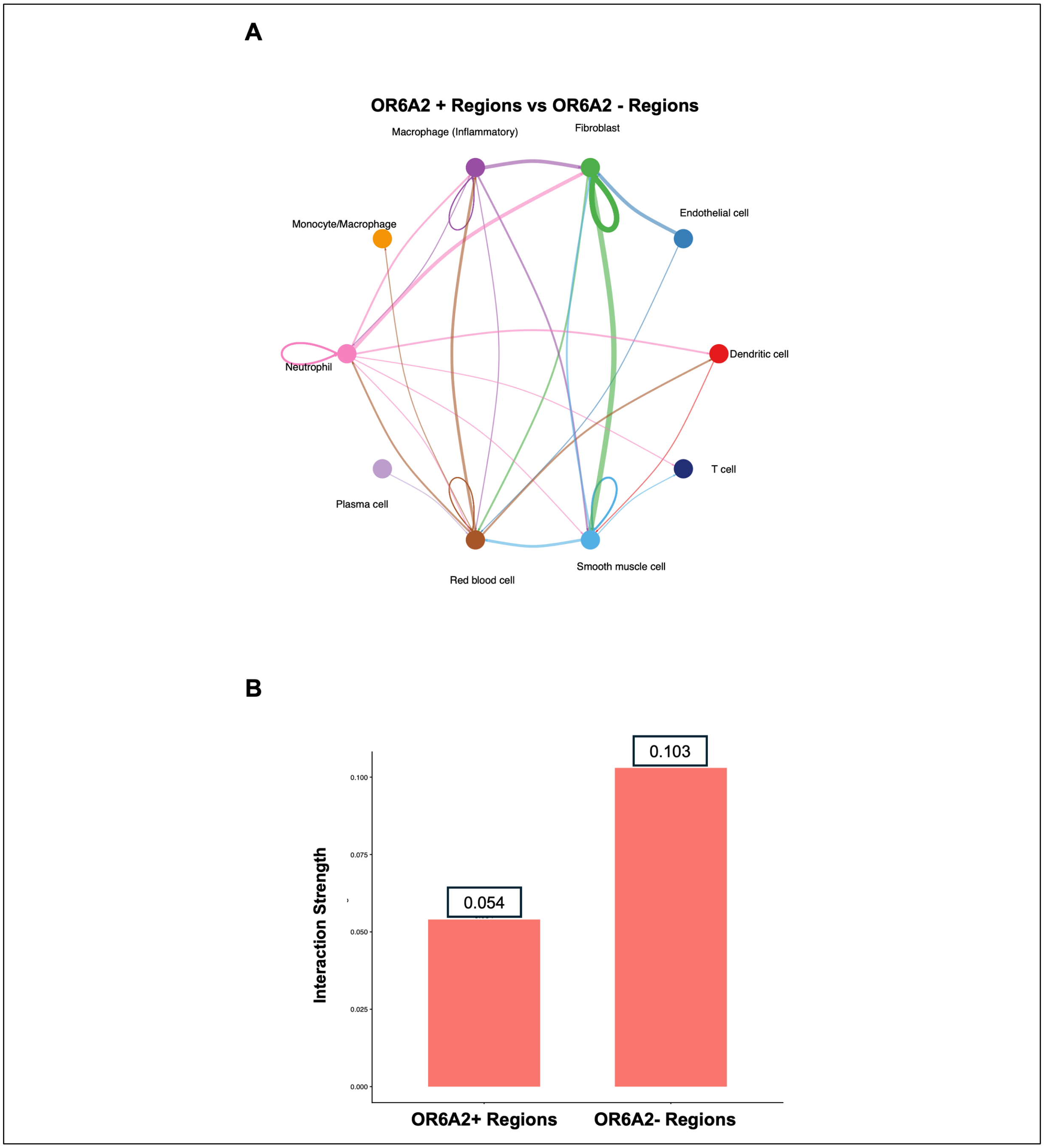


**Figure S11. CellChat analysis of intercellular communication in OR6A2-positive and OR6A2-negative regions of human atherosclerotic plaque**. **(A)** CellChat analysis showing intercellular communication between immune cell populations in OR6A2-positive fields of view (FOVs) compared with OR6A2-negative regions. **(B)** Interaction strength between immune cell populations in OR6A2-positive regions compared with OR6A2-negative regions (n=1 human plaque specimen).

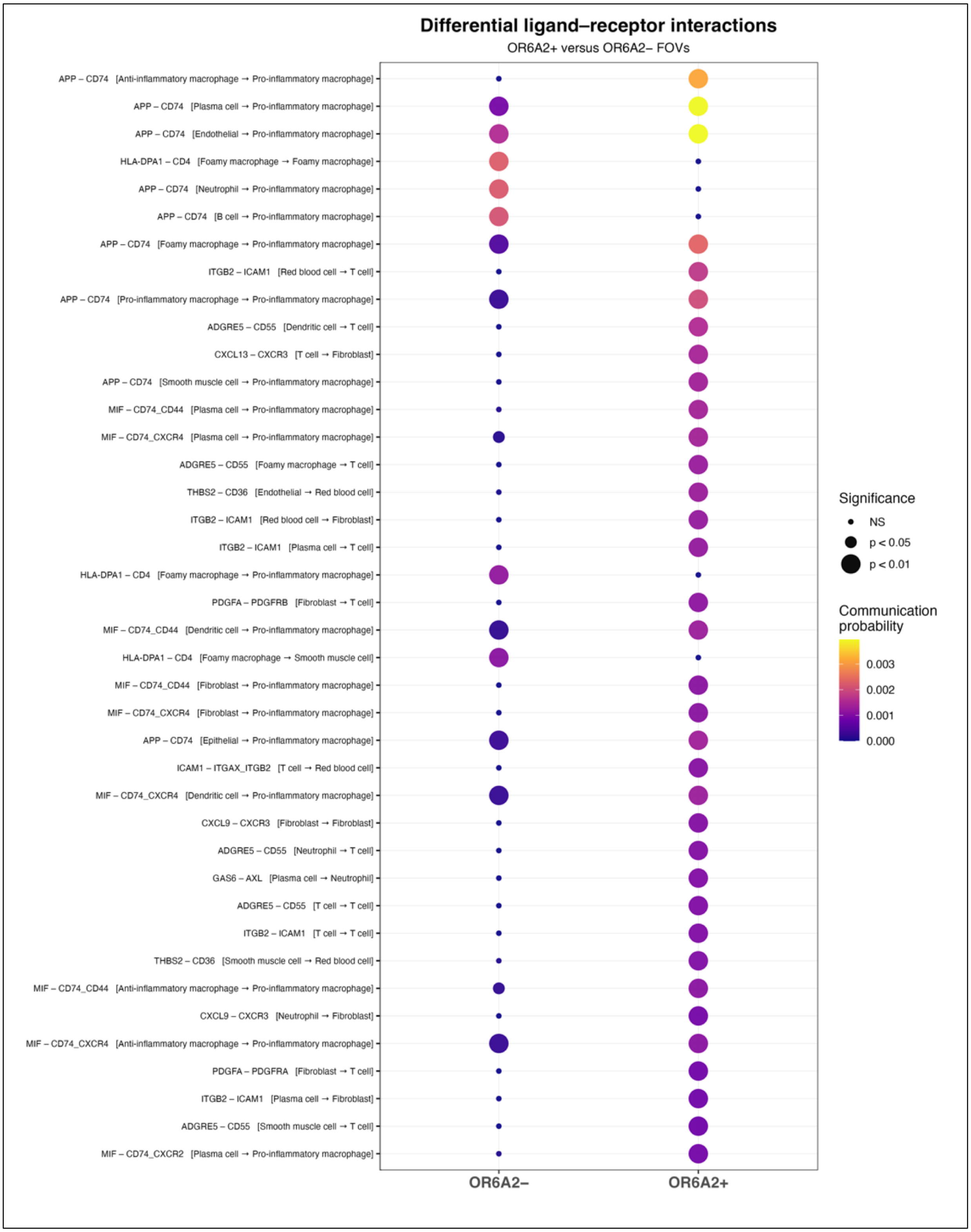


**Figure S12. Differential ligand-receptor interactions in OR6A2-positive and OR6A2-negative regions of human atherosclerotic plaque.** Differential ligand-receptor interactions between OR6A2-positive and OR6A2-negative fields of view (FOVs) (n=1).
